# Peptide Nucleic Acid-Based Biomolecular Condensates Enable Enzyme-Resistant Cargo Retention

**DOI:** 10.64898/2026.12.06.770542

**Authors:** Lainie Beauchemin, David Sarabia-Castillo, Andrei Loas, Bradley Pentelute, Rebecca E. Taylor

## Abstract

Biomolecular condensates are membraneless liquid compartments, which concentrate and sequester key molecules to regulate biochemical activity in the cell. Sequence-programmable, highly-modular synthetic condensates can be designed using the principles of molecular programming to mimic cellular condensate functions for recruiting, organizing and protecting unstable reactants. However, these synthetic nucleic acid-based condensates are limited by their susceptibility to nuclease degradation and instability under harsh conditions, obstacles which limit the field of DNA nanotechnology at large. Peptide nucleic acids (PNAs), synthetic DNA analogs with pseudopeptide backbones instead of phosphodiester backbones, are highly stable even in the absence of counterions, enzyme-resistant, and easily conjugated with peptides, giving them the potential to overcome these stability challenges while retaining the self-assembly capabilities of canonical nucleic acids. In this work, we design and construct the first γPNA-based programmable condensates. We demonstrate that the incorporation of γPNA into DNA nanostar scaffolds confers nuclease resistance to otherwise degradable DNA components, effectively stabilizing hybrid condensates in nuclease-rich environments and demonstrating a transferable protective effect. We foresee the application of PNA-based condensates as heat-resistant, droplet-based microreactors capable of concentrating key reactants and accelerating reactions in a highly specific, parallel, and environment-insensitive manner. More broadly, this work is the first demonstration of γPNA-integration as a strategy for fortification of synthetic nucleic acid nanotechnology systems.

## Introduction

Biomolecular condensates are membraneless compartments formed via liquid-liquid phase separation (LLPS) that organize and regulate biomolecular assemblies, underlying vital cellular processes [1-4]. Such phase separation is driven by multiple weak, noncovalent interactions between “scaffold” molecules, which can harbor affinity for molecular “cargo”, enabling chemical partitioning. Advances in the understanding of these mechanisms have enabled the bottom-up engineering of synthetic condensates with programmable composition and function [5-6].

Canonical nucleic acids like DNA and RNA have been extensively explored as programmable building blocks for condensate design due to their sequence specificity, structural predictability, and modularity. Multivalent DNA assemblies such as multi-armed “star” motifs (called nanostars) partake in numerous weak yet specific hybridization interactions that collectively drive phase separation and determine material properties [7-9]. Resulting biomolecular condensates can be programmed to undergo phase separation with tunable environmental responsiveness and engineered to recruit cargo molecules through sequence complementarity or specific binding interactions [9]. The ability to recruit and concentrate specific molecules into the condensate environment and spatially organize reactions has enabled applications of these synthetic condensates in controlled catalysis, intracellular delivery, and biomarker detection [10-12].

However, the use cases of these DNA structures are limited by their short lifetime in physiological environments like blood, serum, cell lysate, or cell culture media due mainly to their susceptibility to degradation by enzymes [13-15]. For example, a nucleic acid condensate may be designed for detection and retention of a biomarker in a human blood sample, but disintegrate within a few hours along with the biomarker, precluding long-term function. These challenges highlight the need for robust, programmable nucleic acid materials that maintain functionality under biologically relevant environments that could perturb the programmed structure and function of the systems.

To address these limitations, we studied the formation of LLPS systems using peptide nucleic acids (PNA). PNA is a synthetic DNA analogue with a neutral peptide backbone instead of negatively charged phosphodiester backbone, rendering PNA duplexes highly stable against enzymatic degradation and denaturation under low-salt conditions and in organic solvents [16-17]. The propensity of unmodified PNA to aggregate has limited its applications to date, but the versatility of PNA synthesis supports a range of solubilizing modifications to mitigate this issue. To this end, we introduce an L-serine group at the gamma position of the pseudopeptide backbone and conjugate two terminal lysines. The gamma modification not only increases the number of hydrogen-bonding sites on the molecule, enhancing aqueous solubility, but also imparts a chirality that preorganizes the otherwise randomly coiled aegPNA into a right-handed helical conformation, enhancing binding stability [18-20]. Because PNA can bind DNA with high affinity and resists degradation by nucleases, we hypothesized that PNA oligomers with solubility-enhancing modifications (γPNAs) could be integrated into existing DNA nanostar designs to form condensates which not only resist nuclease degradation but also shield otherwise degradable DNA cargo in nuclease-rich environments.

Here, we demonstrate that the incorporation of γ-modified PNAs into multivalent nucleic acid nanostars enables the formation of enzyme-resistant biomolecular condensates (Fig. 1). By sequentially replacing each DNA strand with isosequential PNA oligomers, we generate hybrid assemblies with various amounts of PNA incorporation that retain programmable self-association while exhibiting increased stability at high temperatures, larger ranges of operable ionic strength, and most compellingly, resistance to nuclease degradation. We demonstrate that PNA incorporation not only stabilizes the condensate scaffold but also protects encapsulated cargo, such as DNA client molecules, from enzymatic degradation, enabling sustained molecular retention in nuclease-rich environments. These results establish hybrid PNA condensates as a robust platform for nucleic acid compartmentalization and suggest their utility in applications requiring biochemical function under otherwise destabilizing conditions, including condensate-based microreactors.

**Figure 1.**
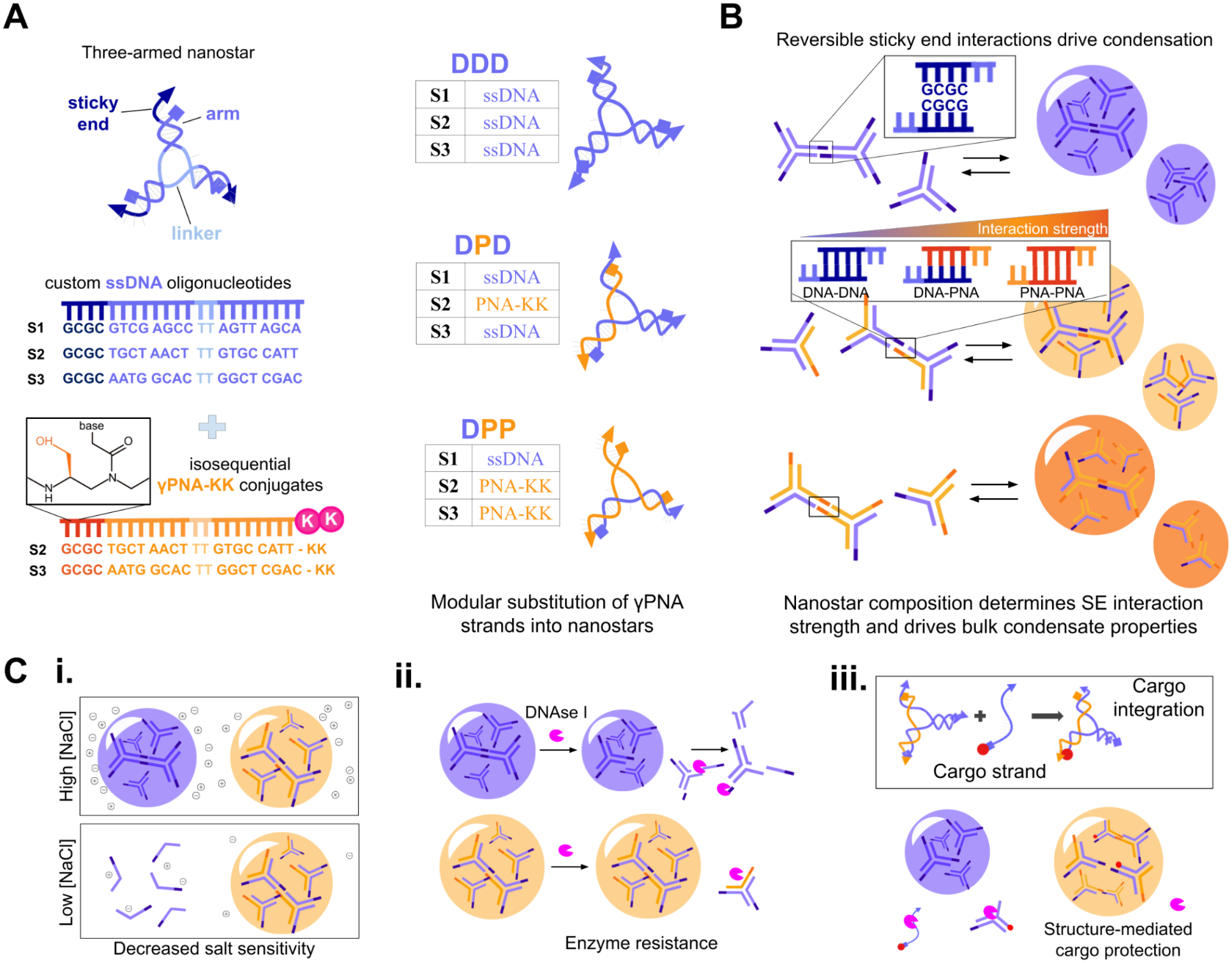
Overview of nanostar composition features and resulting condensate properties. **(A)** Gamma-modified PNA-lysine conjugates are integrated into a relatively small three-strand DNA nanostar to create three isosequential species with varying PNA character. **(B)** Schematic of reversible sticky end interactions driving condensation. Hybrid nanostars result in three different types of sticky end interactions with various strengths. **(C)** Resulting condensates exhibit enzyme resistance compared to their DNA counterparts. **(D)** PNA condensates confer their enzyme-resistance to cargo strands.

## Formation of PNA / DNA Droplets via phase separation of hybrid nanostars

To create a nanostar platform compatible with PNA elements, we designed a Y-shaped DNA nanostar composed of three complementary strands with three self-complementary “sticky end” domains (SEs) [7-9]. Sequences were designed using NUPACK [21]. Using automated flow microscale synthesis (AFMS), we can reliably synthesize 24-mer γPNA-KK conjugates (22-mer oligos plus two C-terminal lysines monomers), allowing isosequential substitution of DNA and PNA strands [22]. The motif is composed of three 22-nucleotide single-stranded oligomers that can be DNA or γPNA-dipeptides for solubility enhancement, which we will refer to as S1, S2, and S3 (see Supplementary Materials for all sequences). We vary nanostar composition from all-DNA to majority-PNA and investigate condensate properties (Fig. 1a). Nanostars formed from three DNA strands are called DDD, while nanostars with one and two γPNA strand substitutions are called DPD and DPP, respectively. Successful nanostar formation was confirmed with size-exclusion chromatography (data not shown).

Nanostar strands were strand-labeled as described in Methods and annealed to form droplets during live confocal imaging. Fig. 2B shows representative DDD, DPD, and DPP systems undergoing LLPS at their phase transition temperatures, which occur at 28 °C, 33 °C, and 53 °C, respectively for the representative system shown. Observing droplet growth at the temperature of formation (T_form_) for 2 hours, we observe spherical droplets for DPD and DDD systems. Notably, the DPP condensates do not result in fused spherical structures, likely due in part to slow fusion kinetics consistent with strong sticky end interactions on small nanostars [23]. This behavior is similar to DNA nanostars of the same structure when average sticky end stability is increased (Fig. S3). However, while DPD condensates only formed when sticky ends and all three strands were present, indicating that multivalent sticky-end interactions were necessary to drive phase separation, DPP condensates demonstrated limited LLPS with only two strands, and even in the absence of sticky ends altogether (Fig. S4). A more detailed discussion of this behavior is included in the supplementary material.

**Figure 2.**
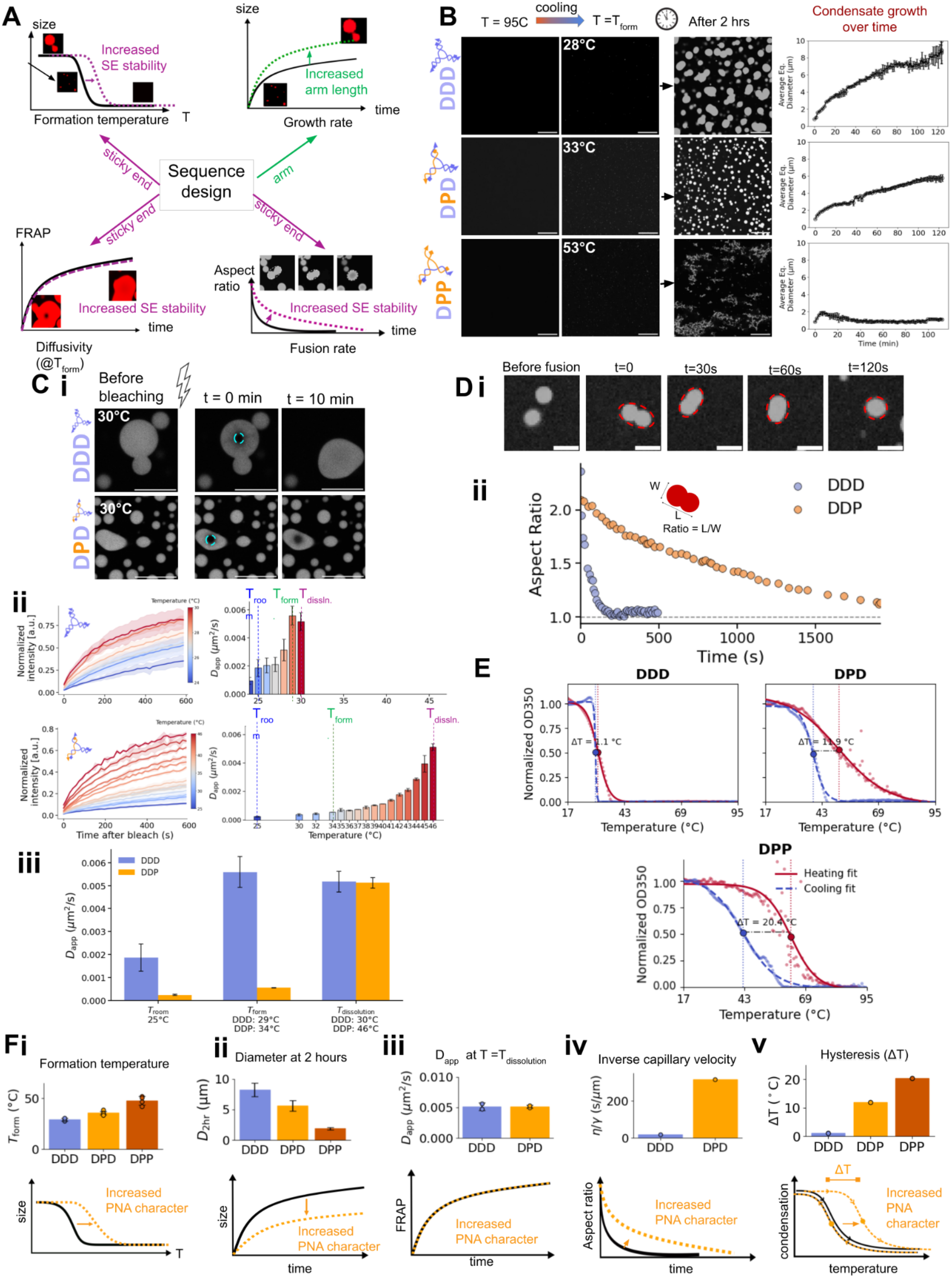
PNA character tunes key physical condensate properties. **(A)** Schematic showing key condensate physical properties. Arrows indicate the design feature through which this property is most tunable. **(B)** Confocal images of DDD, DPD, and DPP nanostar mixes at 95°C (left), the temperature at which condensates first form (middle), and condensates after two hours of growth at T_formation_ (right). Plots show average condensate diameter over time. Scale bars = 25 μm. **(C) (i)** Representative DDD and DPD samples during FRAP. Confocal images show samples before bleaching (left), immediately after bleaching (middle), and 10 minutes post-bleach (right) at respective T = 30°C. **(ii)** Fluorescence recovery curves at temperatures from room temperature to the temperature at which the condensate disperses (T_dissolution_) for DDD (top) and DPD (bottom). Plots show recovery, with shading representing +/-1 S.D (n=3). Plots to the right show D_app_ at each temperature. **(iii)** D_app_ at room temperature, respective formation temperature, and dissolution temperature. **(D)** Analysis of fusion dynamics for DPD and DDD condensates. **(i)** Representative condensate undergoing fusion. **(ii)** Aspect ratio of fitted ellipses of representative samples of DDD and DPD over time are plotted. **(E)** OD350 as a measure of turbidity indicating condensate formation in response to heating and cooling at 1°C/min. **(F)** Key condensate metrics represented for species of increasing PNA character. A clear dependence is seen in all cases.

## Characterization of PNA character as a parameter for programming physical properties

The physical behaviors of DNA nanostar-based condensates are highly programmable because arm, linker and sticky end sequences, as well as star valency, have been shown to predictably drive several physical properties, including diffusivity, surface tension, growth rate, and fusion dynamics [24-29]. A selection of these important design rules and structure-behavior relationships are schematized in Figure 2A and discussed further in SI. Here we introduce PNA character as a new tunable design parameter and therefore seek to understand its effects on key physical properties: (1) formation temperature, (2) growth rate, (3) apparent diffusion coefficient, and (4) fusion dynamics.

### Temperature of formation

We hypothesized the average sticky end duplex stability to be higher as PNA character of the nanostar increases due to the higher stability of PNA/DNA and PNA/PNA duplexes compared to DNA/DNA duplexes [16]. Therefore, we expect to see phase separation at increasingly higher temperatures as PNA character increases. Here, we define T_form_ as the temperature at which droplets first begin to form when cooled at 1°C min^-1^ from 95 °C (Fig. 2B). Indeed, we observe that initial formation occurs on average at 29 °C for DDD, 36 °C for DPD, and 48 °C for DPP.

### Growth rate and fusion dynamics

DPD nanostars exhibit significantly slower growth over the course of two hours than DDD condensates, although both DPD structures and DDD structures are spherical and show both coarsening and coalescence at their respective formation temperatures (Fig. 2B). Notably, however, the DPP condensates do not result in fused spherical structures, likely due in part to slow fusion kinetics consistent with strong sticky end interactions on small nanostars [23] (Fig. S3).

We hypothesize that the slower growth was due at least in part to decreased coalescence vis a vis slower fusion dynamics in DPD than DDD systems, given the higher average sticky end stability. We analyzed confocal time lapses of fusion events in both systems (Fig. 2D(i)). The boundaries of the fusing droplet structure at each timepoint were fit to an ellipse and plotted against time (Fig. 2Dii). We estimated the average inverse capillary velocity of each system (η/γ) and found DPD to be an order of magnitude greater than that of DDD (see Fig. S5, Methods), indicating much slower fusion dynamics at T_form_.

### Diffusion coefficient

FRAP measurements showed that DPD condensates had a lower apparent diffusion coefficient than DDD condensates at matched temperatures below dissolution, consistent with a more arrested condensed phase (Fig. 2C). At their respective dissolution temperatures, the apparent diffusion coefficients did not differ significantly. Individual DPP condensates are not large enough to obtain internal recovery measurements.

### Hysteresis

Regardless of sticky end length, DNA nanostar-based condensates have been shown to reversibly form and disperse at a single phase-change temperature [8]. Notably, we observe that while the DDD condensates disperse at a similar temperature as their formation (T_dissln_ ≃ T_form_), DPD condensates display considerable hysteresis, with the chosen sample condensates dispersing at a temperature 12°C hotter than that at which they formed (Fig. 2C(ii)). To understand the extent of the hysteresis in our hybrid systems, we sequentially cooled and then heated the systems, monitoring condensate formation via turbidity measurements (optical density at 350 nm), which report on increased light scattering upon condensate formation [30] (Fig. 2E, S6). As expected, DDD systems undergo transition at similar temperatures upon both heating and cooling. Hybrid systems notably disperse at higher temperatures than which they form. The size of this effect increases with increasing PNA character, with DPP exhibiting greater ΔT than DPD.

Ultimately, we find that increasing PNA character primarily has effects similar to those of increasing sticky end stability, which we expect because the average duplex stability of hybrid systems is higher than that of all-DNA systems (Fig. 2F; SI). In addition, we find that increasing PNA character results in slower condensate growth, perhaps partially due to slower fusion dynamics. The most notable characteristic of the PNA system which is absent in DNA systems is the substantial hysteresis. Mechanistically, this observed hysteresis suggests separate pathways for assembly and disassembly. The non-reversibility of formation suggests that hybrid condensates may form in favorable environments and persist through unfavorable environmental changes, a considerable advantage for use in fluctuating natural environments.

## Hybrid PNA / DNA condensates exhibit robustness in low-salt concentration, organic solvents, and nuclease-rich environments when compared to their all-DNA counterparts

Current DNA nanostar-based condensates are ill-equipped for long-term function in physiological conditions, which largely precludes their application in biomolecular sensing, storage, and drug delivery. We hypothesized that incorporating γ-modified PNA strands into DNA nanostars could expand the range of environmental conditions under which condensates remain assembled.

We first investigated how PNA incorporation affects condensate formation in low ionic strength environments by annealing condensates in a range of NaCl concentrations (Fig. 3A). Notably, none of the three condensate species formed at 0mM NaCl. Of the three species, DPP condensates formed in the lowest ionic strength solution (10 mM NaCl), while DPD and DDD both formed at 25 mM NaCl. These results demonstrate that partial PNA incorporation can broaden the ionic-strength range over which condensates form, but the effect depends on PNA content and does not eliminate the dependence on salt entirely. Similarly, partial PNA incorporation allows condensates to tolerate higher concentrations of the organic solvent DMSO (Fig. S7) [31].

**Figure 3.**
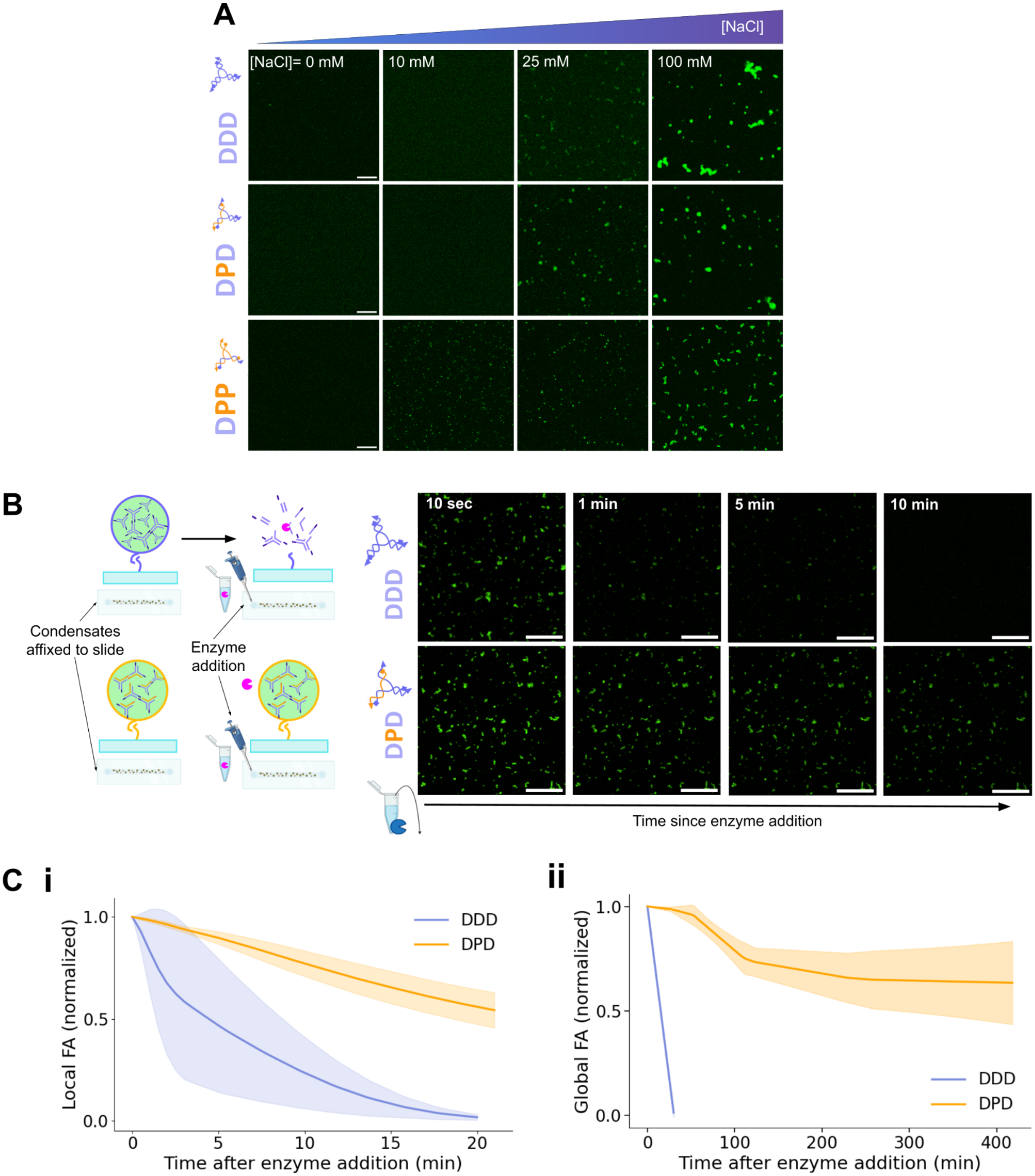
Condensates with increased PNA character form and maintain integrity in low-salt conditions and endonuclease-rich environments. **(A)** Confocal fluorescent images of Cy5-labeled condensates formed at indicated NaCl concentrations. Scale bars = 30 μm. **(B)** Timelapse confocal fluorescence images of immobilized all DNA condensates (top) and DPD condensates (bottom) after the addition of 5U/mL DNase I. Scale bars = 25 um. **(C) (i)** Remaining fluorescent area in a single field of view shortly after enzyme addition, normalized to pre-enzyme area. **(ii)** Average remaining fluorescent area above threshold over 12 fields of view within microchannel, measured at multiple timepoints after enzyme addition and normalized to pre-enzyme. n = 4 for DDD, n = 3 for DPD. Shading represents +/-1 SD.

To assess the ability of hybrid condensates to withstand nuclease-rich environments, we assembled condensates and immobilized them within a microchannel using a strategy based on sequence-specific binding through a biotin–streptavidin complex (Fig. S8). Briefly, linker strands complementary to both a biotinylated ssDNA surface anchor and the nanostar complex were used to capture and immobilize SYBR Safe-labeled condensates on the microchannel surface. This approach distributed condensates across the surface in a manner that enabled their integrity to be monitored following abrupt changes in the surrounding environment. Following immobilization, we immediately exchanged the surrounding buffer for DNase I solution and monitored the change in fluorescent area (FA) observed at the channel surface (Fig. 3B).

Timelapse of the DNA-only system showed rapid FA loss, whereas hybrid condensates retained substantially more of their initial fluorescent area over the same period (Fig. 3C(i)). We further quantified the longer-term response by averaging FA across multiple fields of view over several hours (Fig. 3C(ii)). DNA-only condensates were rapidly disrupted by DNase I, with the integrity completely disrupted after 30 minutes. In contrast, DPD condensates retained a substantial fraction of their initial fluorescent area even after several hours of enzyme exposure. The gradual decline in signal is consistent with progressive condensate shrinkage, although changes in dye binding and fluorescence associated with DNA cleavage may also contribute to the measured signal.

These findings establish PNA incorporation as a strategy for expanding the environmental operating range of nucleic acid condensates. Hybrid condensates exhibit improved tolerance to low-salt and DMSO-rich conditions and substantially enhanced persistence during nuclease exposure. Importantly, these benefits can be achieved through partial PNA incorporation, preserving the DNA component of the assembly while improving its stability under otherwise challenging conditions.

## Hybrid condensates display the ability to recruit and retain environmental cargo

The utility of condensates as functional molecular compartments depends not only on their structural persistence, but also on their ability to interact with their surroundings and exchange molecular cargo. In particular, condensates which can recruit and retain sequence-specific nucleotides and concentrate them within a localized molecular environment can be leveraged to recruit more diverse cargo, such as streptavidin-tagged enzymes [32]. We investigated the condensates’ ability to recruit and retain fluorescently labeled oligonucleotides (Fig. 4).

**Figure 4.**
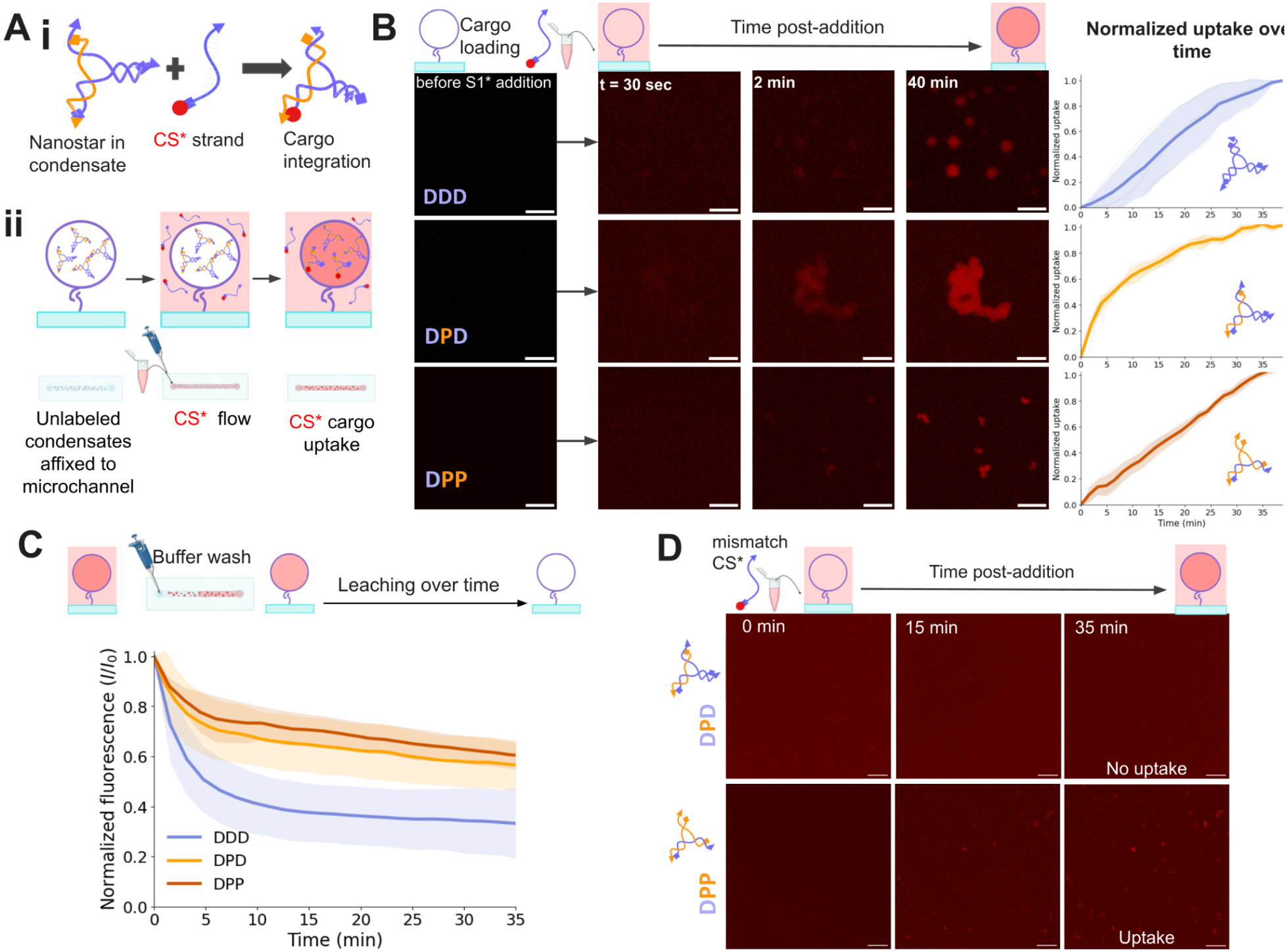
Hybrid DNA-PNA condensates absorb and retain genetic material. **(A)** Schematics showing (i) sequence-specific integration of CS* strand into nanostar and (ii) the process of CS* introduction and uptake into immobilized condensate structures. **(B)** Time lapse images of condensates taken after condensate environment is replaced with 1μM CS*. Graphs show the background-corrected fluorescence detected within the condensate area, normalized to the final reading. Scale bars = 25 μm. Shaded region indicates +/-SD. **(C)** Proportion of fluorescent signal remaining in the condensates after washing of the microchannel. Shaded region indicates +/-SD (n= 3). **(D)** DPP condensates exhibit off-target recruitment. Confocal fluorescent images showing condensate incubation with a sequence-mismatched Cy5-tagged strand, mismatch_CS*. DPD condensates do not exhibit uptake of the mismatched strand, while localization is observed in DPP condensates.

A Cy5-labeled DNA strand (CS*) complementary to the nanostar but lacking a sticky end was introduced into preformed condensates immobilized within a microfluidic channel (Fig. 4A; SI). Confocal time-lapse imaging revealed cargo accumulation within all three condensate species following introduction of CS* into the surrounding solution (Fig. 4B). Notably, DPD condensates exhibited a more rapid increase in internal fluorescence than either DDD or DPP condensates, indicating that incorporation of a single γPNA strand can enhance the kinetics of cargo recruitment. We observed that uptake was selective in the case of DDD and DPD, but that DPP condensates also accumulated an off-target oligonucleotide of the same length (Fig. 4D). This suggests that the DPD uptake mechanism is primarily through hydrogen-bonding of complementary nucleobases, while DPP uptake is at least partially mediated by non-specific backbone or modification-mediated interactions.

We next investigated to what degree the condensates were able to retain the cargo following removal of unbound CS* from the surrounding solution. Immediately following washing of the channel with buffer, we observe that fluorescence remains strongly localized within all species of condensates (Fig. 4C). After 35 minutes, there is a modest trend but no significant difference between the fraction retained across all groups. These findings establish sequence-specific cargo recruitment as an additional functional property of DPD condensates.

## PNA-containing condensates protect integrated DNA cargo from serum-mediated degradation

Having established that PNA incorporation improves condensate robustness and that hybrid condensates can selectively recruit genetic cargo, we next investigated whether these assemblies could protect associated DNA cargo in complex, degrading solutions. We first observed the effect of fetal bovine serum (FBS) on the integrity of whole condensates. Preformed condensates with integrated CS* were monitored post-FBS addition. While the integrity of DDD condensates was completely disrupted after 5 hours in 10% FBS at 35°C, DPD condensates showed only minor shrinkage after 10.5 hours (Fig. 5A).

**Figure 5.**
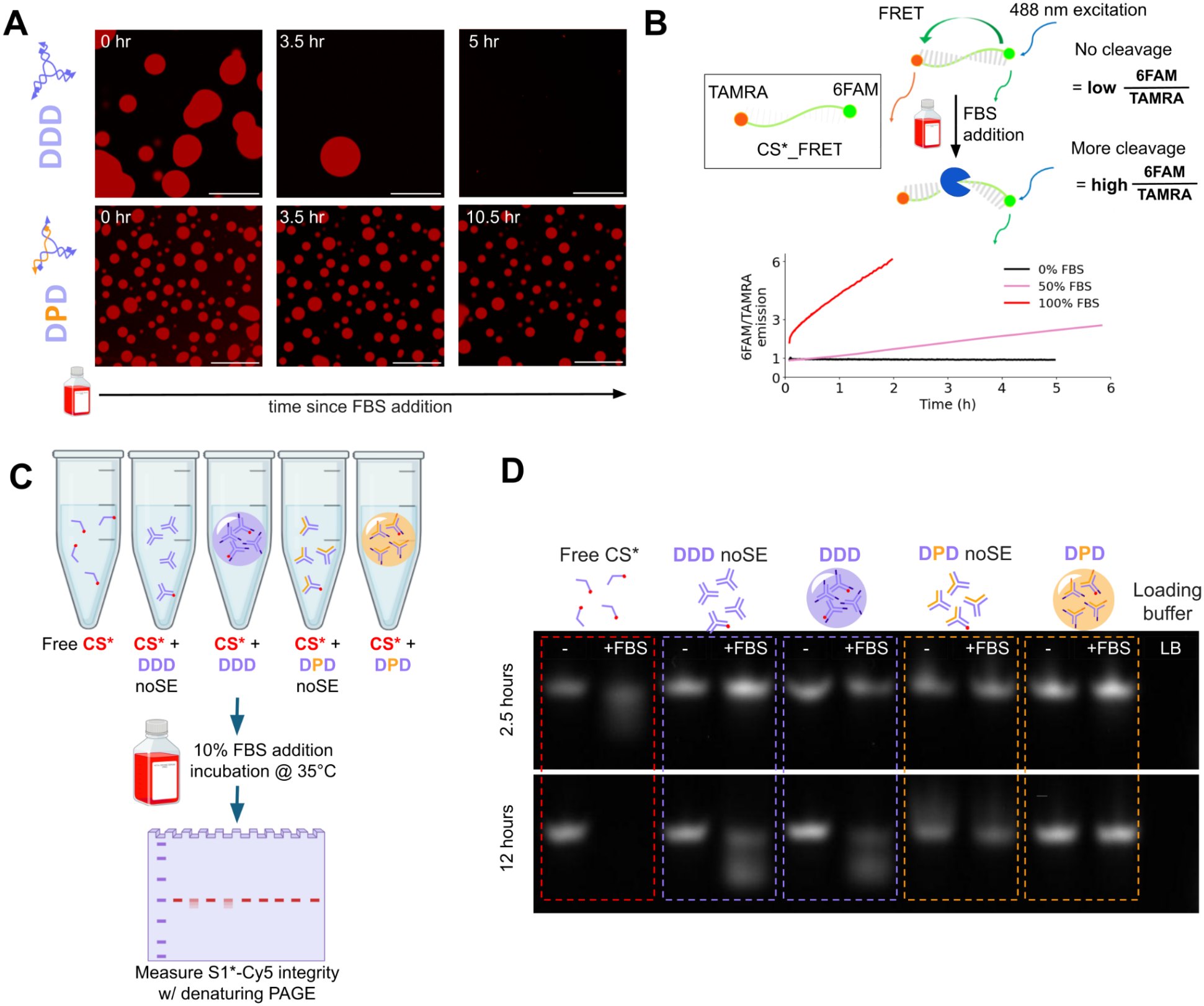
Integration into PNA structures protects cargo from degradation in FBS. **(A)** Confocal fluorescent images of DDD and DPD condensates with CS* integration at 35°C after 10% FBS addition. (B) Schematic of FRET transfer on CS*_FRET cargo strand tagged with 6FAM and TAMRA. FRET signal increases report increased cleavage by exonucleases and endonucleases. Plot shows FRET signal over time when CS*_FRET is incubated in 0%, 50%, and 100% FBS. **(C)** Schematic of cargo protection experiment. Free CS* cargo strand, the same concentration of CS* integrated into DDDnoSE nanostars, DDD condensates, DPDnoSE nanostars, and DPD condensates are formed as described. Samples are incubated in 10% FBS at 35°C for set time and then run on a denaturing PAGE gel. **(D)** Denaturing PAGE gel results after 2.5 hours and 12 hours in FBS.

We hypothesized that enzymatic degradation of condensate scaffold drives the dissolution of condensate structures. To confirm that the CS* is degraded by FBS in solution, we characterized the degradation of an isosequential strand, CS*_FRET, using a Förster resonance energy transfer (FRET)-based assay. We expect cleavage of the CS*_FRET strand to spatially separate the TAMRA acceptor fluorophores from the 6-FAM donor fluorophore and increase the 6-FAM/TAMRA emission ratio. Upon incubation in FBS, we observe an increased emission ratio over time, with more rapid changes at higher serum concentrations (Fig. 5B). This result suggests that serum promotes cleavage of the free DNA cargo and establishes a biologically relevant challenge against which to evaluate condensate-mediated protection.

We hypothesized that degradation-resistant condensate structures would transfer protection when compared to free cargo. To distinguish protection arising from duplex formation from that associated with condensate assembly, we compared free CS*, cargo hybridized to DNA-only or hybrid nanostars that do not form condensates (S1_noSE + S2_noSE + S3_noSE), and cargo integrated into the corresponding condensates (S1 + S2 + S3) (Fig. 5C). Samples were incubated in 10% FBS at 35°C and subsequently analyzed by denaturing polyacrylamide gel electrophoresis (PAGE), which allows intact cargo strands to be distinguished from degradation products. Free CS* was susceptible to degradation following serum exposure, whereas cargo associated with nanostars and condensates showed greater persistence. At the time points analyzed, there seems to be little additional protection conferred by the condensate superstructure assembly, suggesting that hybridization to enzyme-resistant material is a dominant mechanism of protection (Fig. 5D). Still, these findings demonstrate that nucleic-acid condensates can serve not only as environments for recruiting and retaining sequence-specific cargo, but also as protective compartments that prolong the persistence of associated DNA in challenging conditions.

## Discussion

In this work, we demonstrate that incorporation of γ-modified peptide nucleic acids (^L^S-γPNAs) into multivalent nucleic acid nanostars enables the formation of biomolecular condensates with enhanced thermal stability, reduced salt dependence, and resistance to nuclease- and serum-mediated degradation. These results establish PNA incorporation as a general strategy for extending the functional range of nucleic acid-based structures beyond the constraints of canonical nucleic acid systems.

A central finding of this work is that PNA-containing condensates not only resist degradation themselves but also exhibit a transferable protection mechanism in which chemically robust scaffolds stabilize otherwise degradable nucleic acid components and associated cargo. This extends prior observations that biomolecular condensates can modulate reaction environments and stabilize biomolecules through compartmentalization by demonstrating that chemical robustness can be engineered directly into the condensate scaffold to amplify this effect.

The substitution of DNA strands with PNA also provides insights into how scaffold molecule interactions affect condensate behavior. In DPD condensates, sticky-end basepairing interactions appear to dominate condensate behavior as in all-DNA systems. DPD nanostars with no sticky ends do not form condensates, and increasing the PNA content from 0 to 1 strand leads to higher apparent phase transition temperatures, slower condensate fusion, and decreased diffusivity, effects consistent with increasing the average sticky-end lengths in all-DNA systems. One divergent effect that appears when 1 PNA strand is introduced is significant hysteresis, which suggests that backbone-interactions play a greater role in behavior at the high concentration environments of the condensed form. DPP assemblies, on the other hand, form in the absence of sticky ends, do not exhibit liquid-like behavior at any temperature, and recruit non-specific cargo to the condensate environment, suggesting that backbone interactions are a much more dominant force. These results suggest that PNA incorporation allows for tuning of both the thermodynamic and structural properties beyond what is achievable through sequence design alone.

While our access to γPNA synthesis technology enabled us to work with relatively long (22-mer + 2 conjugated lysines) strands, we hypothesize that much shorter strands can be used due to the increased duplex stability of γPNA. Therefore, it would be interesting to explore designs with shorter constituent strands and smaller structural modules. Moreover, because introducing even a single γPNA to a mostly canonical system appears to regulate its properties, future work may explore nanostar assemblies with more arms [7-8, 26] to investigate lower total PNA fractions and their effects on system properties. The ability of hybrid condensates to retain and protect nucleic acid cargo under nuclease-rich conditions has important implications for the design of functional biomolecular materials. In particular, the observed cargo protection suggests that these materials could support reaction compartmentalization and biochemical activity in the presence of competing enzymes, a key requirement for condensate-based sensing and storage.

Overall, this work establishes hybrid PNA/DNA nanostars as a robust and versatile platform for engineering enzyme-resistant biomolecular condensates. More broadly, it demonstrates that the incorporation of synthetic nucleic acid analogs like γPNA can be used to modulate both the physical properties and functional capabilities of DNA nanotechnology systems, even when the majority of the system remains canonical. These findings open new directions for the design of DNA-based structures capable of operating in harsh biochemical environments.

