## Supplementary Materials for "Peptide Nucleic Acid-Based Biomolecular Condensates Enable Enzyme-Resistant Cargo Retention"

- Materials and Methods 3
  - 1.1 Sequence design 3
  - 1.2 DNA oligonucleotide preparation 3
  - 1.3 Automated Flow Microscale Synthesis of gamma-modified peptide nucleic acids 3
  - 1.4 Materials and Methods for γPNA Synthesis and Characterization 3
    - 1.4.1 S2P 3
      - 1.4.1.1 AFMS Synthesis Data 3
      - 1.4.1.2 Global Deprotection and Analytical Data of Crude 4
      - 1.4.1.3 Analytical data of Preparative SCX Purification 4
    - 1.4.2 S3P 4
      - 1.4.2.1 AFMS Synthesis Data 4
      - 1.4.2.2 Global Deprotection and Analytical data of crude 4
      - 1.4.2.3 Analytical data of Preparative SCX Purification 5
    - 1.4.3 S2P_noSE 5
      - 1.4.3.1 AFMS Synthesis Data 5
      - 1.4.3.2 Global Deprotection and Analytical data of crude 5
      - 1.4.3.3 Analytical data of Preparative SCX Purification 5
    - 1.4.4 S3P_noSE 5
      - 1.4.4.1 AFMS Synthesis Data 5
      - 1.4.4.2 Global Deprotection and Analytical data of crude 6
      - 1.4.4.3 Analytical data of Preparative SCX Purification 6
  - 1.5 DNA and PNA condensate assembly 6
    - 1.5.1 Fluorescent labeling of condensate structures 6
  - 1.6 Confocal Fluorescence Microscopy 7
  - 1.7 FRAP analysis and calculation of apparent diffusion coefficients 7
  - 1.8 Preparation of the immobilization microchannel 7
  - 1.9 Turbidity measurements 8
  - 1.10 Condensation Temperature Analysis 8
  - 1.11 Fusion dynamics analysis 8
  - 1.12 DMSO tolerance experiments 9
  - 1.13 Enzyme degradation experiments 9
  - 1.14 Cargo strand uptake and release experiments 10
  - 1.15 Cargo strand uptake and release analysis 10
  - 1.16 Serum-mediated cargo degradation and denaturing PAGE analysis 10
- Supplementary Discussion 12
- Supplementary Figures 16
  - Fig. S1 16
  - Fig. S2 17
  - Fig. S3 18

- Fig. S4 19
- Fig. S5 20
- Fig. S6 21
- Fig. S7 22
- Fig. S8 23

Supplementary Tables 24

- Table S1. Sequence IDs and information. 24
- Table S2. Parameters for automated flow microscale synthesis [2] 25

References 26

### Materials and Methods

#### 1.1 Sequence design

We used NUPACK to determine the nanostar sequences [1]. An arm length of 8 nucleotides, sticky end length of 4 nucleotides, and linker length of 2 nucleotides were chosen based on the following design constraints: (1) total length of each strand must be under ~24 nucleotides in keeping with current PNA synthesis capabilities; (2) sticky ends must be reverse-complementary palindromes and therefore of even length; (3) nanostar units must have a higher melting temperature than the inter-nanostar bonds; and (4) condensates should form above room temperature in an all-DNA system.

#### 1.2 DNA oligonucleotide preparation

Sequences for the DNA strands are provided in Table S1. The oligonucleotides were purchased from Integrated DNA Technologies and were of high-performance liquid chromatography (HPLC) grade purification. The nucleotides were dissolved in Tris(HCl) buffer (pH 8.0, 100mM NaCl) at 100 μM concentrations and stored at -20 °C until use.

#### 1.3 Automated Flow Microscale Synthesis of gamma-modified peptide nucleic acids

All γPNA sequences were synthesized on the automated flow microscale synthesizer (AFMS) system designed and built in the Pentelute Lab (“Tiny Tides II”), which was also used for the coupling of two lysine residues (Lys–Lys) at the C-terminus of specific target γPNA sequences. TentaGel XV RAM (100 μM, 0.23 mmol/g loading) resin was allowed to swell for 15 min and then loaded into a reusable reactor. Unless otherwise noted, the following protocol was used for γPNA synthesis: flow rate = 5.0 mL/min, temperature = 90 °C (amino acid loop), 90 °C (γPNA loop), and ambient temperature (deprotection and DMF wash loop). In all cases, synthesis conditions were identical to the previously described optimized peptide-PNA synthesis conditions. Solid-phase synthesis variables are summarized in Table S2.

#### 1.4 Materials and Methods for γPNA Synthesis and Characterization

Materials and experimental procedures for γPNA synthesis and characterization were as previously reported [2]. Any modifications are detailed below. Unless otherwise specified, all reagents were used as received. Characterization graphs and chromatograms are included in Fig. S1 for S2P and S3P, Fig. S2 for S2P_noSE and S3P_noSE.

### 1.4.1 S2P

###### 1.4.1.1 AFMS Synthesis Data

Sequence: GCGCTGCTAACTTTGTGCCATT-Lys-Lys
Starting Resin Mass: 60.7 mg of TentaGel XV RAM (0.23 mmol/g), yielding C-terminal amide

Synthesis Scale: 14.0 µmol
Synthesis Time: 3.2 h

###### 1.4.1.2 Global Deprotection and Analytical Data of Crude

Crude Resin Mass After Synthesis: 124.9 mg
Percentage of Crude Resin Used for Global Deprotection: 100%
Isolated Crude Mass After Global Deprotection: 36.1 mg
Theoretical Crude Mass After Global Deprotection: 100.5 mg
Yield of Synthesis: 35.9% (relative to resin loading)

Calculated Mass: 6853.7 Da
Observed Mass: 6853.4 Da

###### 1.4.1.3 Analytical data of Preparative SCX Purification

Mass of Crude PNA used for SCX Purification: 35.0 mg
Percentage of Crude: 97.0% (relative to total amount of crude material obtained)
Isolated Pure Mass: 3.0 mg
Yield of Purification: 8.6% (relative to total amount of crude material used for purification)
Final Isolated Yield: 3.0% (relative to resin loading)

**Calculated Mass:** 6853.7 Da
**Observed Mass:** 6853.8 Da

### 1.4.2 S3P

###### 1.4.2.1 AFMS Synthesis Data

**Sequence:** GCGCAATGGCACTTGGCTCGAC-Lys-Lys
**Starting Resin Mass:** 60.0 mg of TentaGel XV RAM (0.23 mmol/g), yielding C-terminal amide
**Synthesis Scale:** 13.8 µmol
**Synthesis Time:** 3.2 h

###### 1.4.2.2 Global Deprotection and Analytical data of crude

**Crude Resin Mass After Synthesis:** 123.2 mg
**Percentage of Crude Resin Used for Global Deprotection:** 100%
**Isolated Crude Mass After Global Deprotection:** 36.1 mg
**Theoretical Crude Mass After Global Deprotection:** 100.0 mg
**Yield of Synthesis:** 36.1% (relative to resin loading)

**Calculated Mass: 6897.7 Da**
**Observed Mass: 6897.5 Da**

###### 1.4.2.3 Analytical data of Preparative SCX Purification

**Mass of Crude PNA used for SCX Purification:** 35.1 mg

**Percentage of Crude:** 97.1% (relative to total amount of crude material obtained)
**Isolated Pure Mass:** 3.1 mg
**Yield of Purification:** 8.8% (relative to total amount of crude material used for purification)
**Final Isolated Yield:** 3.1% (relative to resin loading)

**Calculated Mass:** 6897.7 Da
**Observed Mass:** 6897.9 Da

##### 1.4.3 S2P_noSE

###### 1.4.3.1 AFMS Synthesis Data

**Sequence:** TGCTAACTTTGTGCCATT-Lys-Lys
**Starting Resin Mass:** 60.9 mg of TentaGel XV RAM (0.23 mmol/g), yielding C-terminal amide
**Synthesis Scale:** 14.0 µmol
**Synthesis Time:** 2.9 h

###### 1.4.3.2 Global Deprotection and Analytical data of crude

**Crude Resin Mass After Synthesis:** 114.3 mg
**Percentage of Crude Resin Used for Global Deprotection:** 100%
**Isolated Crude Mass After Global Deprotection:** 30.6 mg
**Theoretical Crude Mass After Global Deprotection:** 79.1 mg
**Yield of Synthesis:** 38.7% (relative to resin loading)

**Calculated Mass:** 5648.5 Da
**Observed Mass:** 5648.4 Da

###### 1.4.3.3 Analytical data of Preparative SCX Purification

**Mass of Crude PNA used for SCX Purification:** 20.1 mg
**Percentage of Crude:** 65.7% (relative to total amount of crude material obtained)
**Isolated Pure Mass:** 1.3 mg
**Yield of Purification:** 6.5% (relative to total amount of crude material used for purification)
**Final Isolated Yield:** 1.6% (relative to resin loading)

**Calculated Mass:** 5648.5 Da
**Observed Mass:** 5648.3 Da

##### 1.4.4 S3P_noSE

###### 1.4.4.1 AFMS Synthesis Data

**Sequence:** AATGGCACTTGGCTCGAC-LysLys
**Starting Resin Mass:** 61.0 mg of TentaGel XV RAM (0.23 mmol/g), yielding C-terminal amide
**Synthesis Scale:** 14.0 µmol
**Synthesis Time:** 2.9 h

###### 1.4.4.2 Global Deprotection and Analytical data of crude

**Crude Resin Mass After Synthesis:** 118.4 mg
**Percentage of Crude Resin Used for Global Deprotection:** 100%
**Isolated Crude Mass After Global Deprotection:** 28.1 mg
**Theoretical Crude Mass After Global Deprotection:** 79.8 mg
**Yield of Synthesis:** 35.2% (relative to resin loading)

**Calculated Mass:** 5692.5 Da
**Observed Mass:** 5692.4 Da

###### 1.4.4.3 Analytical data of Preparative SCX Purification

**Mass of Crude PNA used for SCX Purification:** 20.5 mg
**Percentage of Crude:** 73.0% (relative to total amount of crude material obtained)
**Isolated Pure Mass:** 1.3 mg
**Yield of Purification:** 6.3% (relative to total amount of crude material used for purification)
**Final Isolated Yield:** 1.6% (relative to resin loading)

**Calculated Mass:** 5692.5 Da
**Observed Mass:** 5692.3 Da

#### 1.5 DNA and PNA condensate assembly

DNA and γPNA nanostar components were mixed at equimolar concentrations (5 μM per strand, unless otherwise specified) in Tris(HCl) buffer (pH 8.0) with NaCl concentrations as specified for each (100 mM unless otherwise specified). Mixtures were heated to 95 °C for 3 minutes and annealed by cooling to 25 °C at a rate of 1 °C/min using either a thermocycler (Fisher Scientific SimpliAmp) or a precision stage heater (VAHEAT).

##### 1.5.1 Fluorescent labeling of condensate structures

Two different strategies were used to label condensate structures: (1) intercalating dye and (2) partial integration of fluorescent label strands into nanostars [3–5]. In experiments where intercalating dye was used, SYBR Safe diluted 1:5000 was introduced to condensate post-formation. In experiments where method 2 was used, S1, and S2, S3 were combined to concentrations of 4.5 μM, 5μM, and 5μM respectively. Cy5-tagged S1 with no sticky end, CS*, was added to a final concentration of 0.5μM in an established labeling method.

#### 1.6 Confocal Fluorescence Microscopy

Phase-separated condensates were visualized using confocal fluorescence microscopy. Samples were prepared under identical buffer and concentration conditions as the turbidity measurements and transferred to glass-bottom VAHEAT Smart Substrates with silicone reservoirs (Interherence). The sample was covered with mineral oil to minimize evaporation. Imaging was performed on a Nikon AXR confocal microscope using a 20x objective.

Temperature control was maintained during imaging using a VAHEAT temperature control system (Interherence). Images were acquired at representative temperatures below, near, and above the phase transition identified by turbidity measurements. Condensate formation was identified by the appearance of micron-scale, spherical droplets.

#### 1.7 FRAP analysis and calculation of apparent diffusion coefficients

Fluorescence recovery after photobleaching (FRAP) data was analyzed to quantify the mobility of fluorescently labeled nanostars within condensates. For each measurement, fluorescence intensities were extracted from the bleached region of interest (ROI), an unbleached reference region, and a background region. Background fluorescence was subtracted from both the bleached ROI and reference intensities. To correct for changes in fluorescence unrelated to recovery, including photobleaching during image acquisition, the background-corrected ROI intensity was normalized to the background-corrected reference intensity at each time point.

Normalized recovery curves from individual replicates were fit by nonlinear least squares to the function:

$$F_{fit}(t) = \frac{t}{t+\tau}$$

where $\tau$ is the characteristic recovery timescale. Fits were performed independently for each replicate, and the resulting $\tau$ values were used to calculate apparent diffusion coefficients.

$$D_{app} = \frac{r^2}{\tau}$$

where $r$ is the characteristic radius of the photobleached region and was taken to be 1 μm, and $\tau$ is the fitted recovery timescale. Apparent diffusion coefficients are reported as the mean ± standard deviation across replicate measurements.

#### 1.8 Preparation of the immobilization microchannel

Glass slides and coverslips, measuring 30 mm x 40 mm and 18 mm x 18 mm, were assembled to create a microchannel by sandwiching two pieces of double-sided tape separated by about 5mm. Once the microchannel was sealed, it was soaked in 2 mg/mL biotin in bovine serum albumin (BSA). The microchannel was then incubated in 5% w/v BSA followed by 0.5 mg/mL streptavidin in BSA. Biotin-BSA, BSA, and streptavidin were all purchased from ThermoFisher. Following this incubation, the microchannel was incubated with biotin-conjugated DNA (Fig. S8A, Table S1) at 5 μM in Tris(HCl) buffer (pH = 8.0, 100mM NaCl). The channel was then washed with a buffer, then incubated in linker DNA at 5 μM in the buffer with the same conditions. Finally, the channel was washed with a buffer solution and the pre-annealed condensations were incubated with the immobilization complex at 4°C for at least 2 hours.

##### 1.9 Turbidity measurements

Phase separation of the DNA/PNA nanostar assemblies was quantified through turbidity measurements using a Cary 3500 UV-Vis spectrophotometer. Samples were prepared in Tris(HCl) buffer at pH 8.0 at a total nanostar concentration of 5μM and various NaCl concentrations. Samples were loaded into quartz semi-micro rectangular cuvettes from Agilent (2mm path length, 4mm aperture)

Turbidity was quantified as the apparent absorbance at 350 nm. At 350 nm, nucleic acid absorbance is negligible and signal arises predominantly from light scattering by mesoscale assemblies [6]. Temperature-dependent measurements were performed using a temperature-controlled cuvette holder with a ramp rate of 1°C/min unless otherwise noted.

The apparent condensation temperature ($T_{form}$) was extracted by fitting turbidity versus temperature curves to a sigmoidal function, with $T_{form}$ defined as the inflection point of the fit. Heating and cooling curves were analyzed independently to assess hysteresis.

##### 1.10 Condensation Temperature Analysis

All data analysis was performed using custom Python scripts. Turbidity curves were fit to a four-parameter logistic function:

$$A(T) = A_1 + (A_2 - A_1) / (1 + exp((T_c - T)/k))$$

Where $T_c$ represents the apparent transition temperature and $k$ describes the slope of the transition. Fits were performed separately for heating and cooling datasets.

For each sample, reported $T_c$ values represent the mean of 3 independent measurements. Error bars represent 95% confidence intervals. Plots were generated using Matplotlib, and all fitting was done using Scipy.

##### 1.11 Fusion dynamics analysis

Fusion dynamics were quantified using time-lapse confocal fluorescence microscopy of DDD and DPD condensates. Samples were annealed from 95 °C to their respective formation temperatures ($T_{form}$), and fusion events between neighboring condensates were recorded over time. The boundaries of individual fusing condensate pairs were identified in each image and fit to ellipses. The aspect ratio of each structure was calculated as the ratio of its major axis to its minor axis and tracked over time to quantify the progression toward a spherical morphology. Fusion timescales $\tau_{fusion}$ were extracted by fitting the temporal evolution of the aspect ratio to $AR(t) = 1 + Ae^{-\frac{t}{\tau_{fusion}}}$.

To estimate the inverse capillary velocity, the characteristic fusion timescale was analyzed as a function of the characteristic length scale ($l$) of each fusion event (approximated as the final radius of droplet post-fusion). Under the assumption that the fusion dynamics are governed by capillary relaxation, the relationship between fusion time and characteristic length is approximated by:

$$\tau_{fusion} \approx \frac{\eta}{\gamma} l$$

Where η is the condensate viscosity and γ is the interfacial tension. The inverse capillary velocity $\frac{\eta}{\gamma}$ was determined from the slope of a linear fit of $\tau_{fusion}$ versus $l$. Multiple independent fusion events were analyzed for each condensate species, and the resulting inverse capillary velocities were compared between DDD and DPD systems.

##### 1.12 DMSO tolerance experiments

The tolerance of DNA and γPNA-containing condensates to organic solvent was assessed by confocal fluorescence microscopy. Cy5-labeled condensates were prepared as described above and annealed in solutions containing varying concentrations of DMSO. DMSO solutions were prepared by diluting DMSO to 70% (v/v) in water, while the aqueous buffer consisted of 20 mM Tris(HCl) (pH 8.0) with 250 mM NaCl. Samples were prepared by mixing buffer and DMSO solutions at the following volumetric ratios: 100% buffer, 3:1 buffer-to-DMSO, 1:3 buffer-to-DMSO, and 100% DMSO solution. An additional condition containing 100% DMSO solution with 250 mM NaCl added back was included to assess the effect of ionic strength independently of the aqueous buffer fraction.

Samples were imaged using confocal fluorescence microscopy to assess condensate persistence under each solvent condition. Condensate formation and integrity were evaluated qualitatively based on the presence and morphology of fluorescent structures.

##### 1.13 Enzyme degradation experiments

Each nanostar mix was made by combining 5 uM concentrations of S1, S2, and S3 in Tris(HCl) buffer at pH 8.0 (see SI for sequences). Each nanostar mix was held at 95°C for 3 minutes and then cooled at 1°C per minute to a final temperature of 25°C in a thermocycler (Fisher Scientific SimpliAmp).

Annealed condensates were added to a microchannel, assembled and functionalized as described in section 1.8, Preparation of the immobilization microchannel. Samples were incubated at 4C for at least 2 hours. The channel was then washed with SYBR safe diluted 1:5000 in Tris(HCl) buffer, pH = 8.0, 100mM NaCl, in order to wash away the non-bound condensates and stain the bound condensates for visualization. DNase I (Thermo Fisher) in a 5U/mL concentration was flowed through the channel and the 560 nm channel signal was measured.

##### 1.14 Cargo strand uptake and release experiments

Condensates were prepared by combining S1, and S2, S3 to concentrations of 4.5 μM, 5μM, and 5μM respectively. The CS* strand was not yet included in the mix. Condensates were annealed as previously described and affixed to an immobilization channel. 1:10,000 SYBR Safe was flowed through the channel to allow visualization of the condensates. The condensates were then brought into focus and imaged in the Cy5 channel. The 1 μM CS* was then flowed through the channel and confocal fluorescence imaging was used to obtain time lapses. After exactly 1 hour of uptake, a buffer was flowed through the channel to obtain the leaching data.

##### 1.15 Cargo strand uptake and release analysis

Time-lapse fluorescence images were analyzed using Fiji (ImageJ, NIH). Condensates were identified by thresholding to generate binary masks, which were applied to the background-subtracted fluorescence images to measure the mean fluorescence intensity within condensates at each time point. Background fluorescence was measured from regions outside the condensates and subtracted from the condensate intensity prior to analysis.

For each replicate, the time axis was shifted such that the first image acquired after addition of the fluorescent cargo strand corresponded to $t=0$. Negative fluorescence values arising from background subtraction were set to zero. To ensure that all replicates were analyzed over an identical observation period, fluorescence traces were truncated to the duration of the shortest time series before normalization. Each replicate was then normalized to the maximum background-subtracted fluorescence intensity measured within the truncated time course, such that fluorescence values ranged from 0 to 1.

Normalized traces were interpolated onto a common time grid using linear interpolation and averaged across biological replicates. Data are presented as the mean ± one standard deviation unless otherwise indicated. Data processing and plotting were performed using custom Python scripts (pandas, NumPy, and Matplotlib).

##### 1.16 Serum-mediated cargo degradation and denaturing PAGE analysis

To assess the protection of DNA cargo from serum-mediated degradation, fluorescently labeled CS* cargo strands were incubated either freely in solution, hybridized to non-condensing nanostar assemblies, or incorporated into condensates. Five sample conditions were prepared: free CS*, CS* hybridized to DDD_noSE nanostars, CS* incorporated into DDD condensates, CS* hybridized to DPD_noSE nanostars, and CS* incorporated into DPD condensates. Nanostar and condensate samples were prepared as described above, with the noSE constructs lacking the sticky-end domains required for condensate formation.

Samples were incubated in 10% (v/v) fetal bovine serum (FBS) at 35 °C. Aliquots were collected after 2.5 and 12 hours of incubation and analyzed by denaturing urea polyacrylamide gel electrophoresis (urea-PAGE) to distinguish intact cargo strands from degradation products. Samples were resolved on a 12.5% denaturing polyacrylamide gel containing 8 M urea, prepared using a 29:1 acrylamide:bisacrylamide ratio in TBE buffer, following the protocol described by Summer et al. [7].

Fluorescently labeled DNA strands were visualized using a GelDoc imaging system. The persistence of intact CS* was assessed by comparing the fluorescent bands corresponding to full-length cargo across the different sample conditions and incubation times.

### Supplementary Discussion

#### Non-sticky end-mediated phase separation in DPP samples

We hypothesized that the phase separation of our hybrid system was driven by the multivalent sticky end interactions between fully formed nanostars, which aligns with the established model for all-DNA nanostar systems. We therefore sought to determine that (1) the nanostar subunit forms successfully, (2) the condensates form if and only if all three strands of the nanostar are present, and (3) droplets do not form when the nanostars are missing the sticky end domain.

To demonstrate whether the nanostars formed successfully in solution, we combined three 18-nucleotide strands S1_noSE, S2_noSE, and S3_noSE, which comprise just the arm and linker domains of the nanostar, but no sticky end (Table S1). Because uncharged PNA is not compatible with gel electrophoresis, we used size exclusion chromatography to confirm the successful formation of three-strand complexes in the case of DDD, DPD, and DPP nanostars (data not shown).

To confirm that all three nanostar strands are necessary for condensate formation, we annealed only S2 and S3 of each nanostar species with 10% fluorescent S1_noSE for labeling and used confocal microscopy to check for droplet formation. We found that while all three strands were required for DDD and DPD phase separation, sparse, small spherical aggregates were observed when only PNA S2 (S2P) and PNA S3 (S3P) were annealed together with 10% fluorescent S1_noSE for labeling (Fig. S4A). This suggested that either (a) unlike in DNA systems, sticky end-mediated condensation can still be driven by subunits with sticky end valency <3, or (b) some non-sticky end interaction was driving association.

We annealed a mix of PNA S2 and PNA S3 with no sticky end domain (S2P_noSE, S3P_noSE) and saw similar aggregates (Fig. S4B), confirming to us that the latter was true; that is, in the case of DPP, condensate phase separation is driven by both sticky end interactions and the self-associating tendencies of PNA. Importantly, comparing S2P_noSE + S3P_noSE mixes to full DPP ensembles suggests that non-specific association only accounts for a portion of the condensation behavior, as all three DPP strands form many more condensates than S2P + S3P or S2P_noSE + S3P_noSE.

#### PNA as a tunable parameter for sequence-designed phase behavior

The physical behaviors of DNA nanostar-based condensates are highly programmable because arm, linker, and sticky end sequences, as well as star valency, have been shown to predictably drive several physical properties, including diffusivity, surface tension, growth rate, and fusion dynamics [4,8,9]. In particular, longer sticky ends (and thus stronger network interactions) result in condensate formation at higher temperatures and slower fusion dynamics at those formation temperatures. Similarly, longer nanostar arms have been shown to result in increased condensate growth rate. Here, we introduce PNA character as a new tunable design parameter.

**Temperature of formation.** It is well established that nanostars with higher sticky end duplex stability form condensates which are stable at higher temperatures [3,10]. This parameter is typically tuned by changing the length of the sticky end, but in our case we expect the average sticky end duplex stability to be higher as PNA character of the nanostar increases due to the higher stability of PNA/DNA and PNA/PNA duplexes compared to DNA/DNA duplexes [11]. Therefore, we expect to see phase separation at increasingly higher temperatures as PNA character increases. Indeed, initial formation occurs on average at 29°C for DDD, 36°C for DPD, and 48°C for DPP, confirming that nanostars with higher PNA character form at higher temperatures than isosequential DNA nanostar condensates.

**Growth rate and fusion dynamics.** It has been shown in all-DNA systems that the growth rate of the condensates depends heavily on the diameter of the nanostar subunit, as larger subunits result in faster growth both by coarsening (larger condensates growing at the expense of small ones) and by coalescence (multiple condensates fusing into a single larger condensate) [9]. To our knowledge, there has been no clear association established between sticky end stability and condensate growth rate beyond the effects of sticky end stability on fusion dynamics. It is therefore interesting, since the hybrid nanostars are effectively the same size as the all-DNA stars, that DPD nanostars exhibit significantly slower growth over the course of two hours (Fig. 2B).

Notably, the DPP condensates do not result in fused spherical structures, likely due in part to slow fusion kinetics consistent with strong sticky end interactions on small nanostars [9]. This behavior is similar to DNA nanostars of the same structure when average sticky end stability is increased (Fig. S3). However, incorporation of a single γPNA strand does not produce the same effect; both DPD structures and DDD structures are spherical and show both coarsening and coalescence at their respective formation temperatures.

Given the higher average sticky end stability in our DPD systems, we expected the DPD condensates to fuse more slowly than our DDD condensates. One growth mechanism of condensates is fusion, in which two spherical droplets merge into a single one over time. The dynamics of this fusion process reflect the material properties of the droplets, including their viscosity and surface tension, making it a useful probe of condensate mechanics and molecular rearrangement.

The fusion dynamics were measured by annealing the sample from 95°C to $T_{form}$ and capturing confocal fluorescence images of the growth process over time. The boundaries of the fusing droplet structure at each timepoint were fit to an ellipse and plotted against time. Multiple fusion events were recorded for each condensate species and fitted to obtain τ fusion (Fig. S5). The ratio of the viscosity and surface tension of the droplets, which is known as the inverse capillary velocity, was estimated from the relationship $\tau\text{fusion} \approx (\eta/\gamma) \cdot \text{l}$, where $\eta$ is the viscosity, $\gamma$ is the surface tension, and $l$ is the characteristic length of the droplet [4]. The average inverse capillary velocity of DPD was found to be an order of magnitude greater than that of DDD, indicating much slower fusion dynamics at Tform.

Note that for this assay, Tform was chosen over Tdissolution because the majority of condensate growth, both by fusion and coarsening, occurs immediately after formation, and it is more rare to observe fusion events after cooling and reheating to the dissolution temperature. However, because there is such a stark difference in Dapp at Tform, it is likely that temperature-dependent differences in viscosity may be dominating the observed differences in fusion dynamics.

**Diffusion coefficient.** The diffusion coefficient of a condensate can be determined using confocal fluorescent imaging to measure fluorescence recovery after photobleaching (FRAP) within a condensate, fitting the recovery curve and estimating the diffusion coefficient based on recovery half time (see Methods). Representative images of DDD and DPD condensates before, immediately after, and 10 minutes after photobleaching show fluorescent recovery close to their respective formation temperatures, indicating liquid-like behavior (Fig. 2C).

Because DPP condensates remain as clusters of small (<2 μm) aggregates even up to 12 hours after annealing, subsections of individual condensates cannot be bleached with the necessary precision.

Prior nanostar studies have established that increased sticky end stability decreases the apparent diffusion coefficient of a condensate when compared at constant temperature; for instance, at room temperature, condensates with more stable sticky end interactions between nanostars have been shown to have lower internal mobility (and therefore lower $D_{app}$) than condensates with less stable interactions [29].

However, this is not always an appropriate comparison, since temperature-dependent condensate properties like diffusivity appear to vary based not on absolute temperature, but relative to the system's temperature of formation ($T_{form}$). It is often more appropriate to compare diffusivity between condensates at constant distance from $T_{form}$. For example, Sato et al. quantified $D_{app}$ for various nanostar designs at $T_{form} - 1°C$ using FRAP and found that sticky end length had little correlation to the diffusivity just before the melting temperature [4]. Thus, the temperature at which FRAP is performed must be carefully considered when attempting to compare diffusivity between nanostar designs.

To better elucidate the temperature dependence of our system, we performed a FRAP temperature sweep for both DDD and DPD systems from room temperature ($T_{room}$) to just below the temperature at which condensates transitioned from the two-phase state to the one-phase state ($T_{dissolution}$). As expected, higher temperatures yield faster fluorescent recovery. When measured at both Troom and Tform, DDD condensates appear to have a much higher Dapp than DPD condensates, indicating greater internal mobility at those temperatures; however, when measured at $T_{dissolution}$, there is no significant difference between the two species. This is consistent with the finding that sticky end length does not influence internal molecular mobility in DDD systems when measured just below the state-change temperature between dispersed and droplet states [4].

**Hysteresis.** Regardless of sticky end length, DNA nanostar-based condensates have been shown to reversibly form and disperse at a single phase-change temperature [3]. Notably, while the DDD condensates disperse at a similar temperature as their formation ($T_{dissolution} \simeq T_{form}$), DPD condensates display considerable hysteresis, with the chosen sample condensates dispersing at a temperature 12°C hotter than that at which they formed.

To understand the extent of the hysteresis in our hybrid systems, we sequentially cooled and then heated the systems, monitoring condensate formation via turbidity measurements (optical density at 350 nm), which report on increased light scattering upon condensate formation [6] (Fig. S6). As expected, DDD systems undergo transition at similar temperatures upon both heating and cooling. Hybrid systems notably disperse at higher temperatures than those at which they form. The size of this effect increases with increasing PNA character, with DPP exhibiting a greater $\Delta T$ than DPD.

The OD350 measurement alone is insufficient to fully describe the phase separation temperatures due to potential confounding factors such as adhesion, aggregation, and condensate size. Therefore, we sought to validate the turbidity findings with confocal fluorescence images of our samples taken during heating and cooling using a precision stage heater. In the cases of DDD and DPD, phase transitions were observed at roughly the same temperature regions as predicted by the turbidity data. The DPP condensates appear to become even more clustered upon heating, which is likely the cause of the highly variable scattering intensity. Images confirmed a larger hysteresis gap (difference between transition temperatures between the cooling and heating cycles) in the DPD and DPP samples when compared to the DDD samples.

Mechanistically, this observed hysteresis suggests separate pathways for assembly and disassembly. One possibility is that in the case of DDD and DPD, sticky end-mediated, sequence-specific interactions initiate condensation, while backbone-mediated, nonspecific interactions may contribute to association at the condensed-phase concentration. This would explain the greater energy necessary to disperse condensates than is released upon initial formation. Assuming this is the case, there is no indication that this history-dependent system behavior is unique to temperature fluctuations; the non-reversibility of formation suggests that hybrid condensates may form in favorable environments and persist through unfavorable environmental changes, a considerable advantage for use in fluctuating natural environments.

Ultimately, we find that increasing PNA character primarily has effects similar to those of increasing sticky end stability, which we expect because the average duplex stability of hybrid systems is higher than that of all-DNA systems. In addition, we find that increasing PNA character results in slower condensate growth, perhaps partially due to slower fusion dynamics. The most notable characteristic of the PNA system which is absent in DNA systems is the substantial hysteresis.

### Supplementary Figures

#### Fig. S1

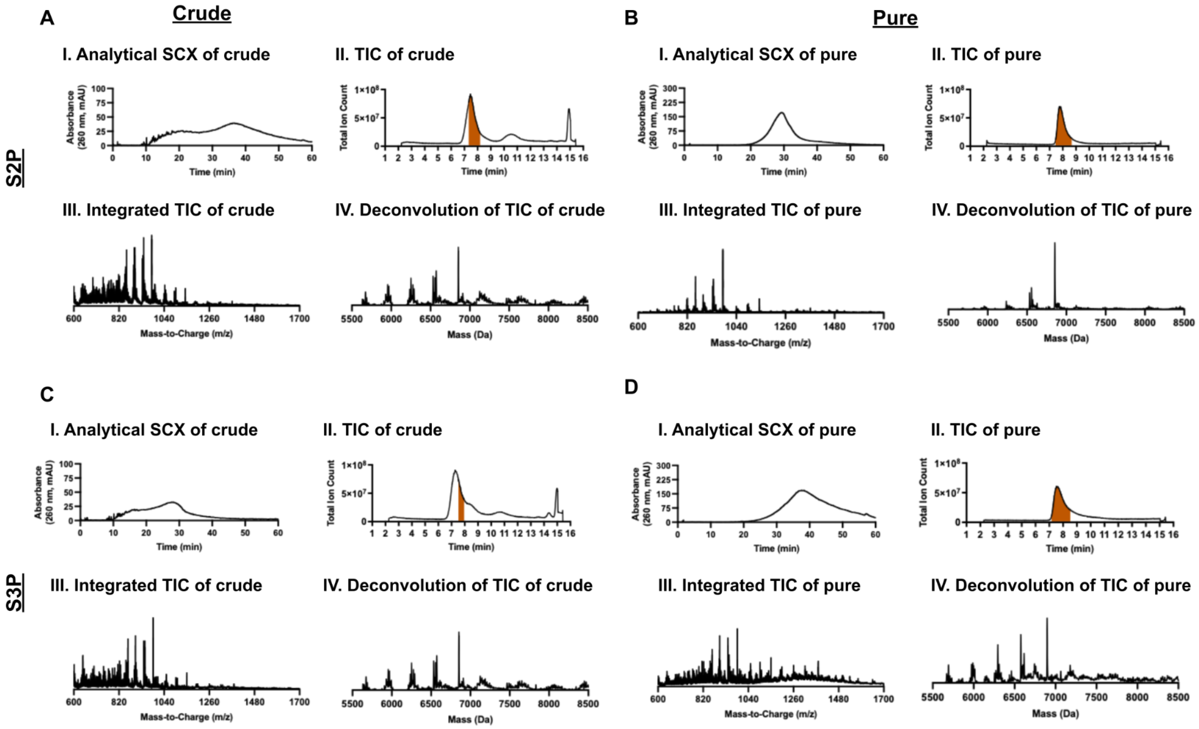

**Figure S1. Characterization of S2P and S3P γPNA-peptide conjugates.** Characterization shown for S2P crude fraction **(A)**, S2P purified fraction **(B)**, S3P crude fraction **(C)** , and S3P purified fraction **(D)**. For each fraction: **(I)** Analytical SCX chromatogram of fraction, with detection at 260 nm. **(II)** TIC of crude fraction following injection into a high-resolution Q-TOF LC-MS instrument. **(III)** Integrated LC-MS mass-to-charge spectrum of crude corresponding to the area depicted in (II). **(IV)** Deconvoluted mass spectrum confirming the presence of fully assembled strand in the crude product.

### Fig. S2

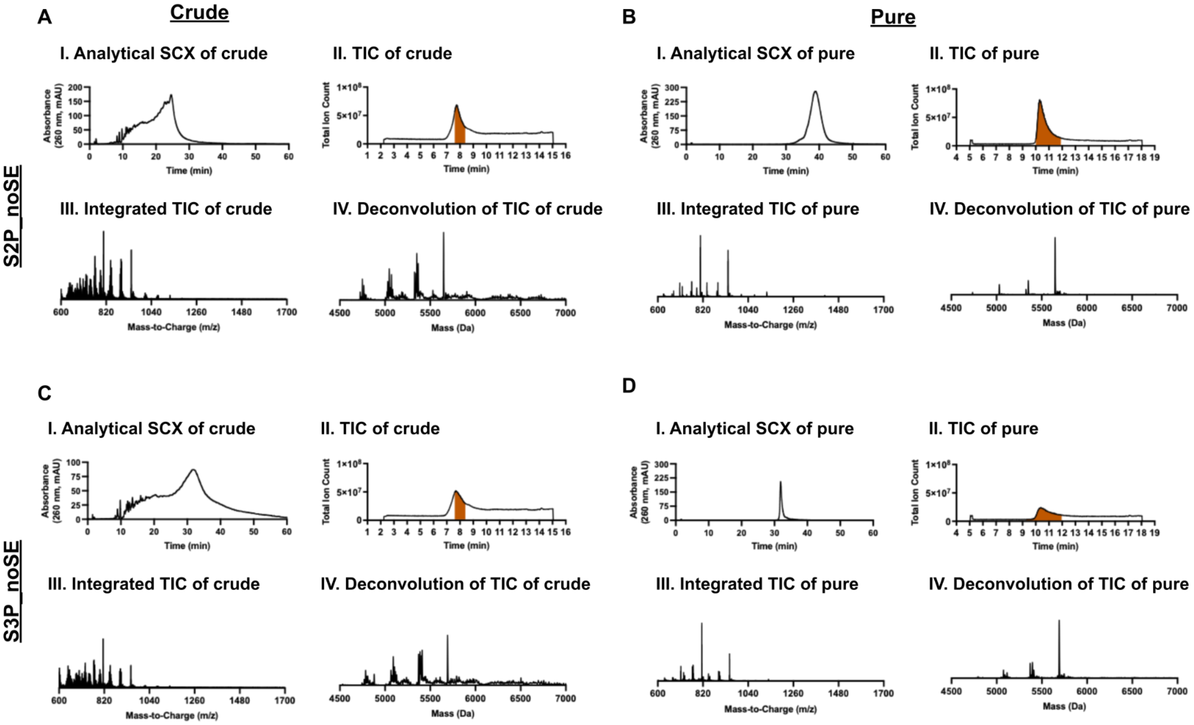

**Figure S2. Characterization of S2P_noSE and S3P_noSE γPNA-peptide conjugates.** Characterization shown for S2P_noSE crude fraction **(A)**, S2P_noSE purified fraction **(B)**, S3P_noSE crude fraction **(C)**, and S3P_noSE purified fraction **(D)**. For each fraction: **(I)** Analytical SCX chromatogram of fraction, with detection at 260 nm. **(II)** TIC of crude, following injection into a high-resolution Q-TOF LC-MS instrument. **(III)** Integrated LC-MS mass-to-charge spectrum of crude corresponding to the area depicted in (II). **(IV)** Deconvoluted mass spectrum confirming the presence of fully assembled strand in the crude product.

### Fig. S3

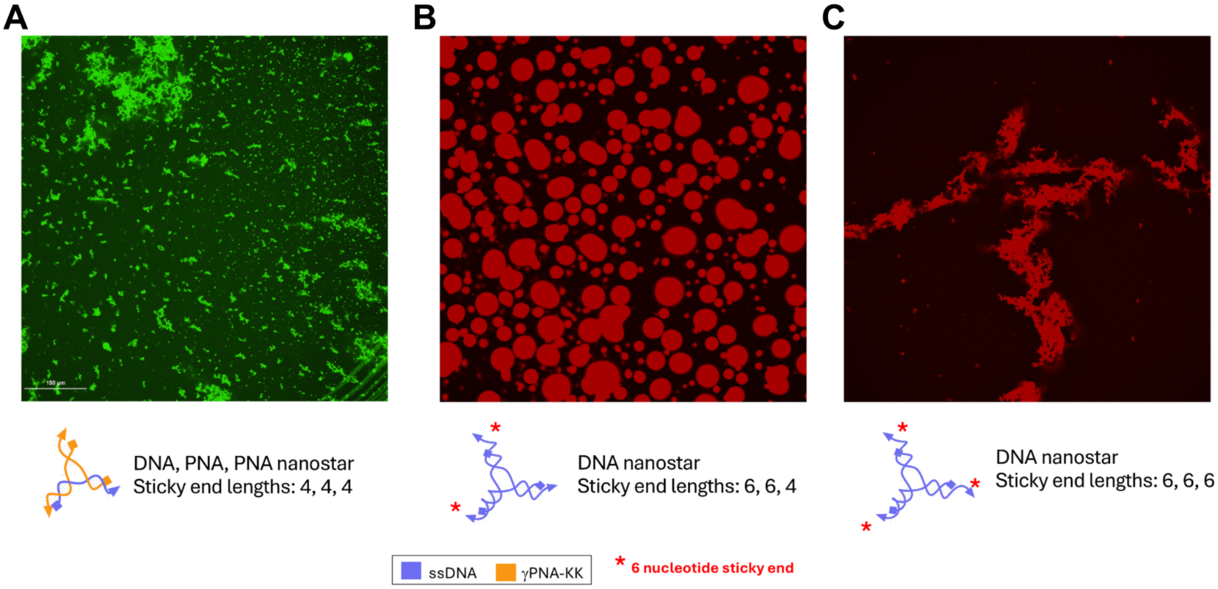

**Figure S3. Increasing sticky end stability disrupts the coalescence behavior of DNA and PNA nanostars. (A)** DPP nanostars (8nt arms, 4nt sticky ends) after 3 hours condensation at formation temperature. **(B)** DNA condensates with 8nt arms, 2 sticky ends of length 6 (S2_6nt_SE, S3_6nt_SE) and 1 sticky end of length 4 (S1) after three hours growth at formation temperature. **(C)** DNA condensates with 8 nt arms and 3 sticky ends of length 6 (S1_6nt_SE, S2_6nt_SE, S3_6nt_SE) after three hours growth at formation temperature.

### Fig. S4

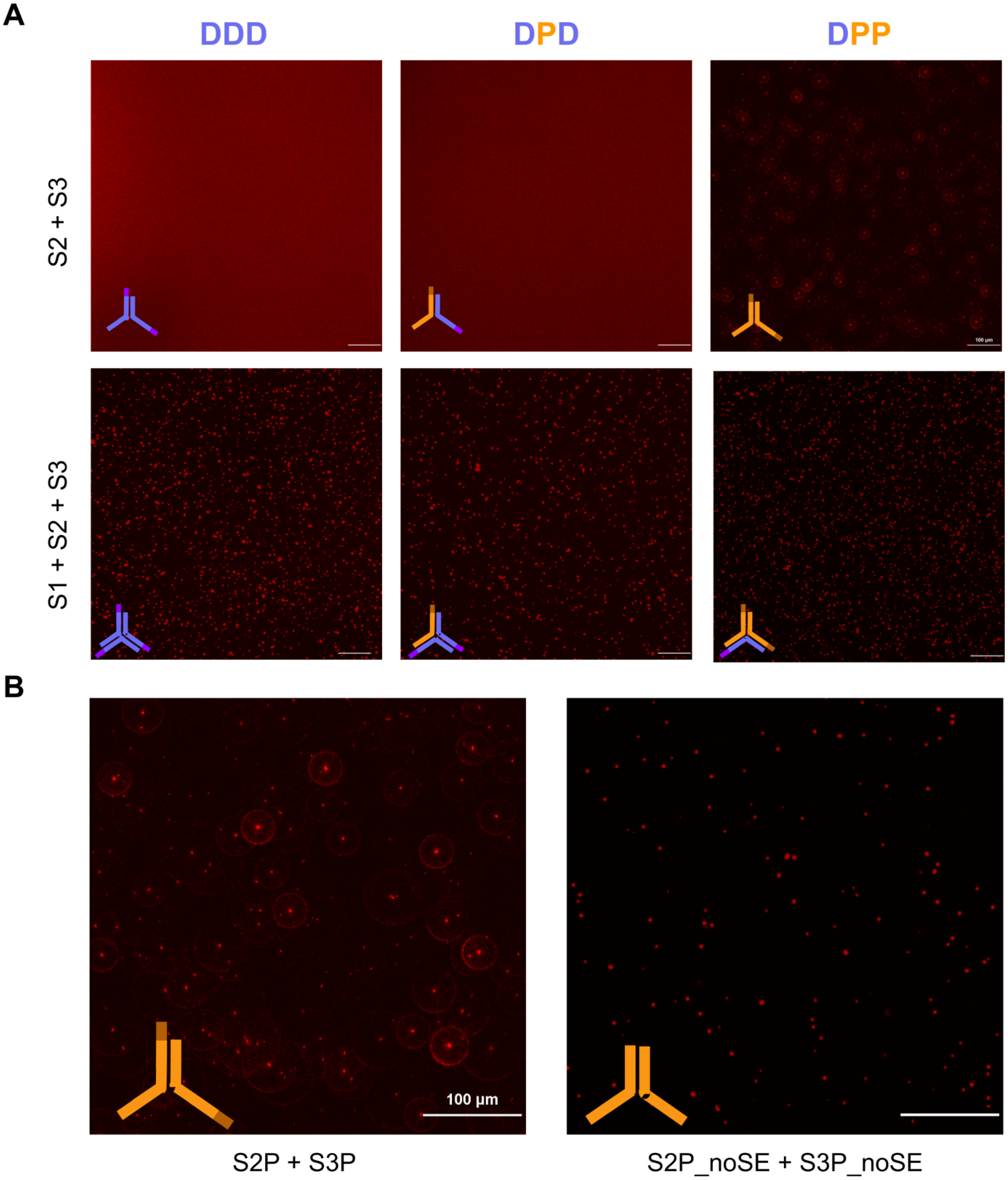

**Figure S4. Assessing condensate formation in the absence of fully-formed nanostar modules. (A)** Confocal fluorescence images of S2 + S3 of each species of nanostar (top row), compared to S1+S2+S3 of each species (bottom row). **(B)** Confocal fluorescence images of the S2 + S3 mix of the DPP nanostar after annealing, with and without sticky ends.

### Fig. S5

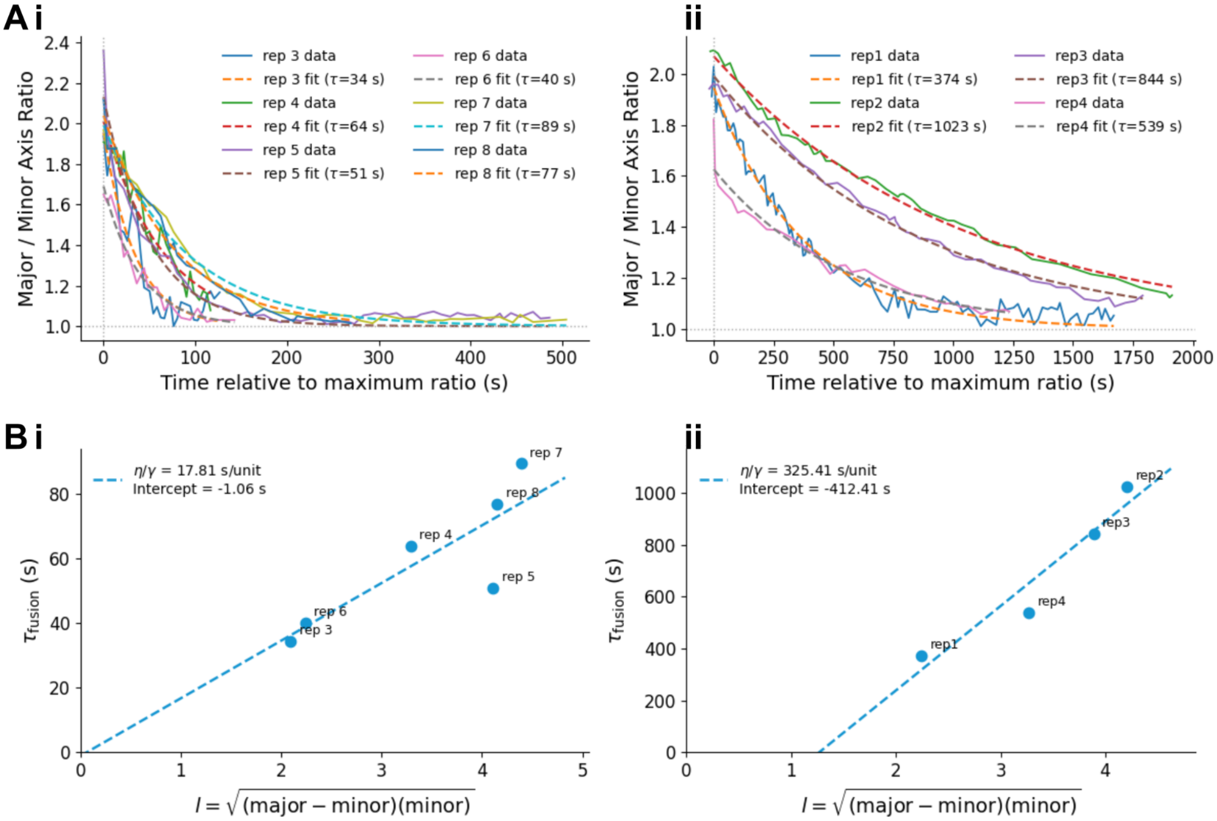

**Figure S5: Quantitative analysis of fusion dynamics of DDD and DPD condensates. (A)** Time course of the aspect ratios of the DNA droplets composed of (i) DDD nanostars and (ii) DPD nanostars. **(B)** Plots of $\tau_{\text{fusion}}$ vs. characteristic length l for (i) DDD droplets and (ii) DPD droplets. Fitted slope corresponds to inverse capillary velocity ($\eta/\gamma$).

### Fig. S6

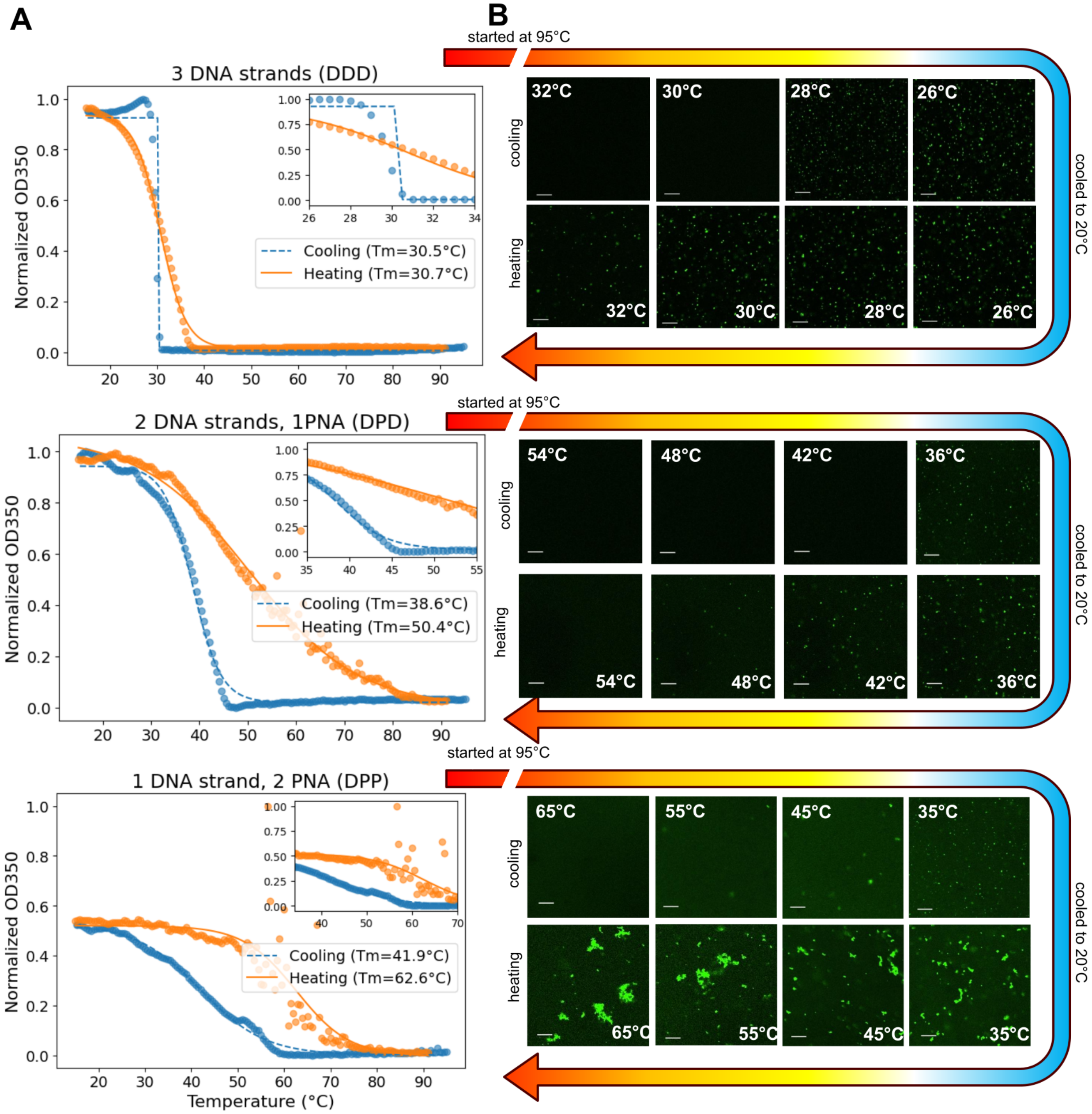

**Figure S6: Validating OD350 measurements as useful readouts of condensate formation. (A)** OD350 absorbance curves over cooling from 95°C → 15°C and subsequent heating from 15°C → 95°C, as shown in Fig. 2E. Upper right panels zoom in on transition temperatures. **(B)** Condensates on a stage heater undergoing live confocal imaging from 95°C → 25°C and subsequent heating from 25°C → 95°C.

### Fig. S7

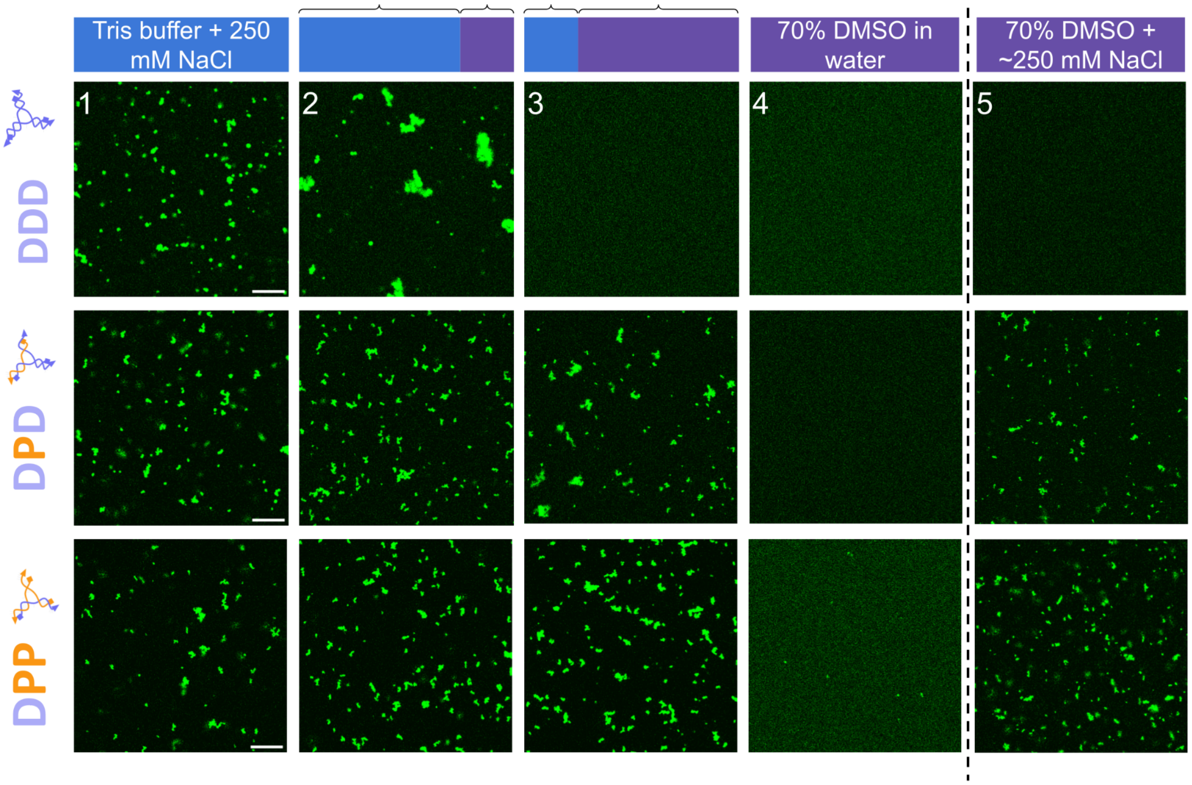

**Figure S7: Hybrid condensates can form at higher concentrations of DMSO than their DNA counterparts.** DMSO Confocal fluorescent images of Cy5-labeled condensates formed at various combinations of DMSO solution (70% DMSO in $H_2O$) and buffer (20 mM aqueous Tris buffer with [NaCl] = 250 mM). Numbered columns show condensates formed at (1) 100% buffer solution, (2) 3:1 buffer-to-DMSO ratio, (3) 1:3 buffer to DMSO ratio, (4) 100% DMSO solution, (5) 100% DMSO solution with 250 mM NaCl added back.

### Fig. S8

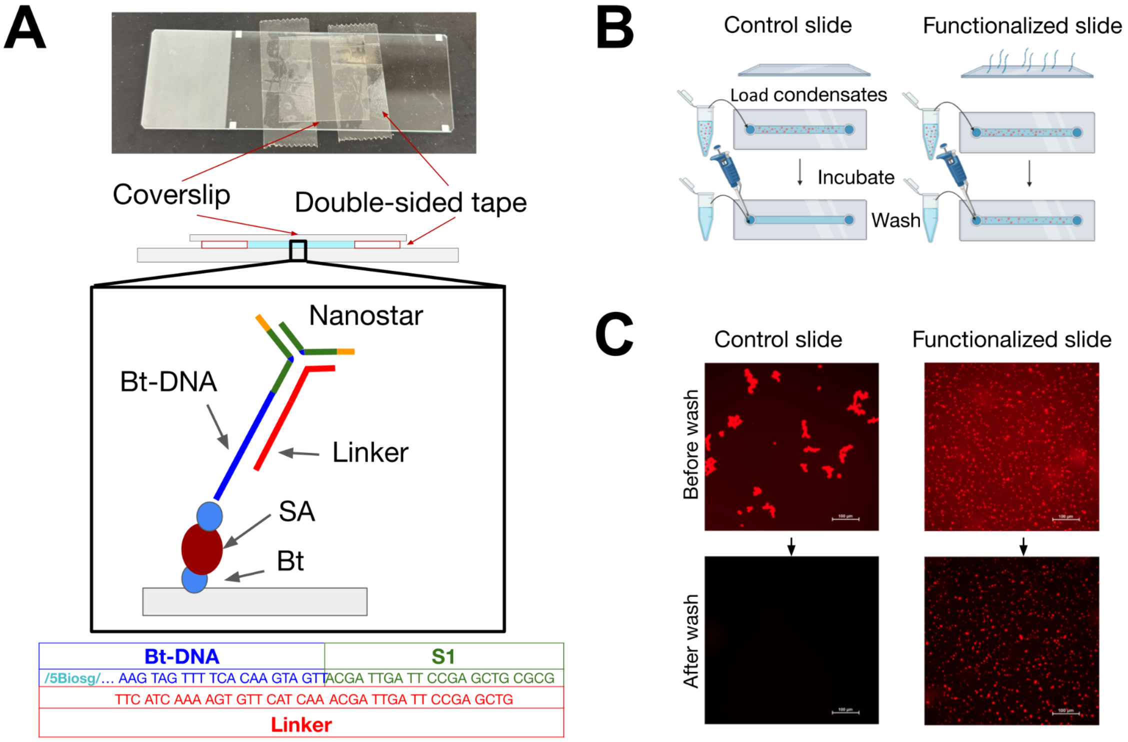

**Figure S8. Condensate immobilization scheme within a DIY microchannel. (A)** Schematic of the microchannel assembly used to immobilize condensates in a sequence-specific manner. A biotinylated ssDNA strand (BtDNA) participates in a biotin-streptavidin complex fixed to the glass slide, while a linker strand with mutual complementarity to the biotinylated strand and the nanostar binds the condensates. **(B)** Schematic showing of the microchannel through which condensates are imaged. **(C)** Epifluorescence images show condensates before and after washing in the presence and absence of immobilizer functionalization.

### Supplementary Tables

| Sequence ID | Backbone | Sequence |
|---|---|---|
| S1 | DNA | 5' - GCGC GTCG AGCC TT AGTT AGCA - 3' |
| S2 | DNA | 5' - GCGC TGCT AACT TT GTGC CATT - 3' |
| S2P | PNA | N - GCGC TGCT AACT TT GTGC CATT-Lys-Lys - C |
| S3 | DNA | 5' - GCGC AATG GCAC TT GGCT CGAC - 3' |
| S3P | PNA | N - GCGC AATG GCAC TT GGCT CGAC-Lys-Lys - C |
| S1_noSE | DNA | 5' - GTCG AGCC TT AGTT AGCA - 3' |
| S2_noSE | DNA | 5' - TGCT AACT TT GTGC CATT - 3' |
| S2P_noSE | PNA | N - TGCT AACT TT GTGC CATT-Lys-Lys - C |
| S3_noSE | DNA | 5' - AATG GCAC TT GGCT CGAC - 3' |
| S3P_noSE | PNA | N - AATG GCAC TT GGCT CGAC-Lys-Lys - C |
| CS* | DNA | 5' - Cy5 - GTCG AGCC TT AGTT AGCA - 3' |
| mismatch_CS* | DNA | 5' - Cy5 - GAAC AGTG TT GTGA CGCA - 3' |
| CS*_FRET | DNA | 5' - TAMRA - GTCG AGCC TT AGTT AGCA - 6FAM - 3' |
| S1_6nt_SE | DNA | 5' - GCGCGC GTCG AGCC TT AGTT AGCA - 3' |
| S2_6nt_SE | DNA | 5' - GCGCGC TGCT AACT TT GTGC CATT - 3' |
| S3_6nt_SE | DNA | 5' - GCGCGC AATG GCAC TT GGCT CGAC - 3' |
| BtDNA | DNA | 5' - biotin - ACGTACGTACGTTTTTCACAAGTAGTTTTCACAAGTAGTTTTCACAAGTAGTT - 3' |
| Linker | DNA | 5' - TGGACTCCAAAGCCGGACAACTACTTGTGAAAACTACTT - 3' |

Table S1. Sequence IDs and information.

| **Parameter** | **Condition** |
| --- | --- |
| Temperature | Ambient temperature in reactor<br>90 °C for both activation loops |
| Flow Rate | 5.0 mL/min |
| Coupling Step | γPNA: 17 pump strokes<br>0.20 M amino acid stock in amine-free DMF<br>0.18 M activator stock in amine-free DMF |
| | Amino Acid: 17 pump strokes<br>0.40 M amino acid stock in amine-free DMF<br>0.38 M activator stock in amine-free DMF |
| Deprotection Step | γPNA: 55 pump strokes<br>ambient temperature of 40% piperidine in amine-free DMF with 2% formic acid |
| | Amino Acid: 55 pump strokes<br>90 °C of 40% piperidine in amine-free DMF with 2% formic acid |
| Wash Step | γPNA: 128 pump strokes with amine-free DMF |
| | Amino Acid: 192 pump strokes with amine-free DMF |

Table S2. Parameters for automated flow microscale synthesis [2]
